# Isothermal Titration Calorimetry as a Multiligand Platform for Resolving Non-Additive Melatonin, Cannabinoid, and Insulin Binding to Aβ42

**DOI:** 10.64898/2026.12.01.770593

**Authors:** Deepika Regmi, Merna Gorgy, Khushi Jariwala, Irana Maratbekova, Julia Mendez, Qingyu Zhou, Chuanhai Cao

**Affiliations:** Department of Pharmaceutical Sciences, College of Pharmacy, University of South Florida, Tampa, FL 33612, USA; Department of Chemistry, 4202 E. Fowler Avenue, University of South Florida, Tampa, FL 33620, USA; College of Arts and Sciences, ISA 2015, University of South Florida, Tampa, FL 33620, USA; College of Public Health, University of South Florida, Banyan Cir, Tampa, FL 33612, USA; Department of Neurology, Morsani College of Medicine, University of South Florida, Tampa, FL 33612, USA

**Keywords:** Isothermal titration calorimetry, Alzheimer’s disease, Melatonin, Cannabidiol, Δ^9^-tetrahydrocannabinol, Insulin, Ligand

## Abstract

Isothermal titration calorimetry (ITC) provides a uniquely powerful, label–free platform for directly quantifying the thermodynamic forces that govern complex biomolecular interactions. Because Alzheimer’s disease is increasingly addressed through multi-target combination strategies, both the four individual ligands and their pairwise mixtures were examined to determine whether simultaneous engagement of Aβ42 is additive, synergistic, or antagonistic. Here, ITC is applied as a comprehensive analytical tool to resolve ligand binding that depends on aggregation state in a structurally heterogeneous peptide system. Using monomeric and oligomeric Aβ42 as models, we systematically quantify the interactions among melatonin, cannabidiol (CBD), Δ⁹–tetrahydrocannabinol (THC), insulin, and their equimolar combinations within a unified thermodynamic framework. By integrating single–ligand and multiligand titrations, we introduce a novel ITC–driven strategy that directly resolves non–additive binding behavior, enabling quantitative discrimination between interaction modes that are cooperative, competitive, and controlled. While individual ligands define intrinsic binding parameters, mixture titrations reveal consistent antagonistic interactions (CI > 1), demonstrating constrained, non–cooperative engagement of heterogeneous peptide surfaces. Oligomeric Aβ42 consistently exhibits enhanced binding affinity and multivalency, reflecting increased surface heterogeneity and interaction capacity. Critically, ITC reveals that increased affinity does not necessarily correspond to synergistic interaction; instead, ligand combinations exhibit enthalpy–driven, entropy–penalized binding, governed by thermodynamic balance. Collectively, these findings highlight ITC as a mechanistically definitive and generalizable framework for resolving multicomponent ligand binding and providing a new standard for analyzing drug combinations and advancing the rational design of multivalent interaction strategies.

## 1. INTRODUCTION

Isothermal titration calorimetry (ITC) is a uniquely powerful biophysical technique for the direct, label-free, and quantitative characterization of biomacromolecule–ligand interactions, providing mechanistic insight into the fundamental thermodynamic forces that govern molecular recognition (1, 2). ITC measures binding interactions directly through the heat released or absorbed during binding events under near-physiological conditions (3). Among available interaction analysis methods, ITC provides a complete thermodynamic profile of molecular interactions, allowing simultaneous determination of affinity (Kd), stoichiometry (n), enthalpy (ΔH), and entropy (ΔS) from a single experiment (4). This comprehensive energetic resolution makes ITC especially valuable for interrogating complex binding mechanisms involving conformational heterogeneity, multivalency, or cooperative effects, features that are often inaccessible to affinity–only or signal–dependent assays (5). Importantly, ITC is uniquely suited to evaluate not only individual ligand interactions but also defined multicomponent systems, enabling systematic thermodynamic evaluation of potential synergistic, additive, or antagonistic binding behaviors (6, 7).

Alzheimer’s disease (AD) is a multifactorial neurodegenerative disorder and the leading cause of dementia (8, 9), characterized clinically by cognitive decline and pathologically by extracellular β-amyloid (Aβ) plaques, intracellular tau neurofibrillary tangles, synaptic dysfunction, and neuroinflammation (10–12). Among the different aggregation states of Aβ, soluble Aβ42 oligomers are widely considered the most toxic and biologically active forms, impairing synaptic function, inducing oxidative stress, calcium dysregulation, mitochondrial dysfunction, and neuroinflammatory responses (13–17). Despite extensive efforts targeting these pathological features, therapeutic translation has remained limited, underscoring the need for improved mechanistic understanding at the molecular level (12, 18, 19). The high failure rate of AD clinical trials, particularly in late-stage development, further highlights fundamental challenges in target selection, disease heterogeneity, trial design, and timing of intervention (20, 21). Given the structural heterogeneity of Aβ42 (22), resolving ligand interactions across its aggregation states remains a critical challenge, which ITC effectively addresses by directly quantifying binding to monomeric and oligomeric forms.

A major challenge in molecular interaction analysis is accurately characterizing ligand binding to heterogeneous biomolecular targets. Many commonly used approaches rely on labeling, surface immobilization, or indirect readouts and often report apparent affinity alone, thereby masking the underlying thermodynamic contributions. In contrast, ITC directly resolves both enthalpic and entropic contributions to binding, enabling a mechanistic distinction between interactions that may appear similar based on affinity but arise from fundamentally different energetic origins (23). This level of resolution is particularly important for aggregation-prone peptides such as Aβ42, where ligand interactions may differ substantially between monomeric and oligomeric states and may involve cooperative or multicomponent binding behavior. By directly measuring the thermodynamics of defined ligand combinations, ITC enables true cooperative effects to be distinguished from simple additive binding.

In this context, a set of neuroactive and metabolic modulators, including melatonin, **cannabidiol (CBD), and Δ^9^-tetrahydrocannabinol (THC)**, was selected for their distinct pharmacological profiles and emerging relevance to neurodegenerative and neuropsychiatric disorders (24, 25). **Melatonin** exhibits potent antioxidant, anti-inflammatory, mitochondrial–stabilizing, and neuroprotective properties (26), while **CBD** is a non-intoxicating phytocannabinoid derived from Cannabis sativa with a broad molecular target profile (27). **THC**, the primary psychoactive component of cannabis (28), modulates neurotransmission, synaptic plasticity, and immune responses in the central nervous system (29). Collectively, melatonin, CBD, and THC represent pharmacologically diverse neuroactive compounds that target complementary neural pathways involved in circadian regulation, inflammation, oxidative stress, and synaptic function (30, 31). Their mechanistic diversity and central nervous system penetrance support continued investigation into their therapeutic relevance, particularly in complex neurological disorders where single-target strategies have shown limited success (32, 33). Insulin, a peptide hormone produced by pancreatic β-cells, regulates glucose metabolism (34, 35), supports neuronal survival, synaptic plasticity, neurotransmission, and cognition (36), and is locally produced in specific brain regions (37). Together, these ligands may provide a diverse and well–defined test system for assessing how ITC resolves both individual and multiligand binding thermodynamics in structurally heterogeneous peptide assemblies. Because AD pathology is increasingly addressed through multi-target and combination-based strategies, testing both the individual ligands and their pairwise mixtures is essential to determine whether simultaneous Aβ42 engagement is additive, synergistic, or antagonistic, thereby informing the rational design of future combination therapeutics.

The overarching goal of this study is to establish ITC as a quantitative and mechanistically informative platform for characterizing the thermodynamic and binding properties of Aβ42 interactions (monomeric and oligomeric forms) with melatonin, CBD, THC, and insulin **(Figure 1)**. Specifically, this study aims to quantitatively compare how individual ligands bind to both monomeric and oligomeric forms of Aβ42, resolving differences in binding affinity, stoichiometry, and thermodynamic driving forces across conformational states. In parallel, equimolar (1:1) ligand combinations are examined to determine whether combinatorial interactions yield measurable changes in binding affinity or thermodynamic signatures relative to single-ligand interactions. This integrated approach yields a complete thermodynamic map of ligand–Aβ42 interactions at both the individual and combinatorial levels, highlighting the power of calorimetric analysis to resolve additive versus non-additive engagement across aggregation states.

**Figure 1.**
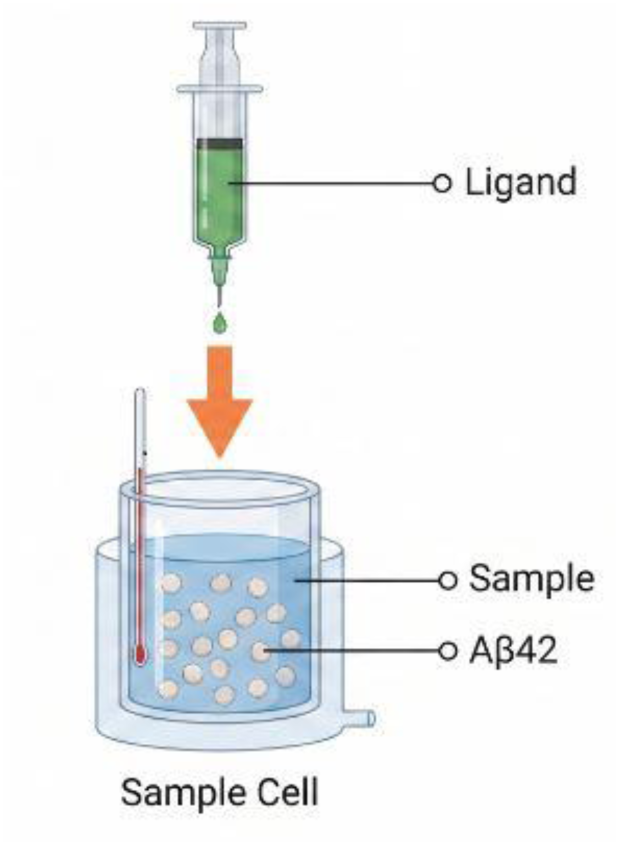
Schematic representation of an isothermal titration calorimetry (ITC) experiment. A ligand solution contained in the injection syringe is sequentially titrated into the sample cell containing the Aβ₄₂ peptide (monomers/oligomers). Each injection results in a binding interaction between the ligand and the sample, producing measurable heat changes that the calorimeter detects. This figure was created with BioRender and subsequently reviewed, edited, and verified by the authors for scientific accuracy.

## 2. MATERIALS AND METHODS

### 2.1 Preparation of Monomeric and Oligomeric Aβ42

Synthetic amyloid-β42 (Aβ42) peptide was obtained from CPC Scientific (AMYD-003; Cat. No. CU-10-0128). To ensure monomerization and remove pre-aggregated species, Aβ42 was initially dissolved at 2 mg/mL and treated with 1,1,1,3,3,3-hexafluoro-2-propanol (HFIP) to a final peptide concentration of 1 mg/mL. The solution was incubated at 37 °C overnight to disrupt secondary structure and aggregate seeds. Following incubation, the peptide solution was aliquoted into microcentrifuge tubes, lyophilized to remove HFIP, and stored at −80 °C until further use. For preparation of monomeric Aβ42, HFIP-treated lyophilized peptide was reconstituted in 2.5% (v/v) DMSO at room temperature for 5 min and subsequently diluted with ice-cold 1× phosphate-buffered saline (PBS) to the 100 μM working concentration. For oligomeric Aβ42, the HFIP-treated peptide was similarly reconstituted in 2.5% (v/v) DMSO at room temperature for 5 min, diluted with ice-cold 1× PBS to a final concentration of 10 µM, gently vortexed, and briefly centrifuged to remove bubbles. The solution was then incubated at 4 °C for 24 h to promote controlled oligomer formation, as confirmed by Western blot analysis and transmission electron microscopy **(Figure S3)**.

### 2.2 Sample Preparation

Melatonin (CAS-73-31-4), THC (1972-08-3), and insulin (CAS-11061-68-0) were purchased commercially from Sigma-Aldrich, while CBD was provided as a gift from David Greene at www.UD-labs.com. Melatonin and CBD were dissolved in 100% anhydrous dimethyl sulfoxide (DMSO) to prepare stock solutions at 200 mM. THC was dissolved in 100% ethanol to a final concentration of 7 mM. Insulin was dissolved in acidified water to obtain a stock concentration of 275 IU/mL (approximately 1.6 mM). All stock solutions were aliquoted and stored at −20 °C until use.

### 2.3 Western Blot Analysis

Western blot analysis was performed to confirm the presence of monomeric and oligomeric Aβ42 species. Equivalent amounts of each sample were diluted in 6% β-mercaptoethanol and 1XPBS. Protein samples were then loaded (60 ng/well) and separated on a 10% Bis-Tris gel. Precision Plus protein Dual Color Standards (Bio-Rad, #1610374) were used as molecular standards. Following electrophoretic separation, proteins were transferred into a 0.2-micron polyvinylidene difluoride (PVDF) membrane (Bio-Rad) using a wet transfer assay (Millipore Cat: IPFL00010). Membranes were first blocked with 0.2% I-Block buffer for 1 hour at room temperature to minimize nonspecific binding. Blots were then incubated overnight at 4 °C with the primary antibodies diluted in blocking buffer, including the monoclonal antibody 9A9 (MegaNano Diagnostics Inc.) for oligomeric Aβ and the monoclonal mouse anti-Aβ antibody 6E10 (1:2000; Covance) for monomers, with gentle agitation. After primary antibody incubation, membranes were washed three times for 5 min each with 1× PBS containing 0.1% Tween-20 (PBST), then incubated with the appropriate horseradish peroxidase (HRP)-conjugated secondary antibodies diluted in blocking buffer for 1 h at room temperature. Immunoreactive bands were detected using an enhanced chemiluminescence (ECL) substrate (Thermo Scientific, Prod. No. 34078) and visualized with a Bio-Rad imaging system.

### 2.4 High-Performance Liquid Chromatography (HPLC)

The separation of individual compounds and their mixtures was carried out using high–performance liquid chromatography (HPLC) (Agilent 1260 Infinity) equipped with a C18 reverse–phase column to assess potential interactions based on chromatographic separation profiles. For HPLC analysis, stock solutions of Melatonin (dissolved in DMSO), THC (in ethanol), and Insulin (in H₂O/HCl) were diluted to 0.5 mg/mL in HPLC-grade water. A 100 µL aliquot of each sample was injected onto the HPLC column through the injection port to initiate chromatographic separation under optimized conditions. The mobile phase consisted of solvent **A** (0.1% TFA and 100% H_2_O, pH 7) and solvent **B** (0.1% TFA and 100% ACN, pH 7). The separation was performed using linear gradient elution starting at 5% **B** and 95 % **A** at time zero and 100 % **B** and 0% **A** at 50 minutes. Under these conditions, compounds were separated based on their differential hydrophobic interactions with the stationary phase, with elution occurring at characteristic retention times as the proportion of organic solvent (e.g., acetonitrile) increased.

### 2.5 Isothermal Titration Calorimetry (ITC)

Isothermal titration calorimetry experiments were conducted using a NanoITC instrument (TA Instruments, New Castle, DE). Isothermal titration calorimetric experiments were carried out with monomeric and oligomeric states of the Aβ42 peptide in the presence of individual drugs: Melatonin, CBD, THC, and Insulin, and their mixtures (Melatonin/Insulin, Melatonin/THC, Melatonin/CBD, THC/Insulin, and CBD/Insulin) in a ratio of 1:1. The peptide samples were loaded in the sample cell of the isothermal titration calorimeter, and the reference cell was filled with Milli-Q water. The Aβ42 concentration was 2 µM and used immediately to avoid premature aggregate formation. The 1.2 mL sample cell was filled with 2 µM Aβ (1−42) solution, and the 250 µL syringe was filled with 50 µM drug solution. The experiment was run at 25 °C. All solutions were prepared in 1×PBS buffer, pH 7.4. Samples were degassed before each experiment. Both the titrant and the peptide were dissolved in the same buffer. To study the binding of different drugs (Melatonin, CBD, THC, and Insulin) with Aβ42, ITC experiments were performed by titrating 50 µM solutions of drugs to the Aβ42 at a constant interval of 350s, setting the instrument’s stirring speed at 200/250 rpm, with 8 μL of test samples injected into the calorimeter cell, 25 injections. In the same way, the drug mixtures at a 1:1 ratio (50 μM each) were titrated into the sample cell with a volume of 8 μL at a constant interval of 350s with 2 μM Aβ42. The first injection for each calorimetry experiment was 2 µL and discarded from the dataset, while the remaining injections were typically 8 µL.

The heat changes were measured after each addition. Background heat from dilution of ligand was measured by conducting a titration of ligand into buffer alone. Control experiments were performed by titrating drugs into 1xPBS under the same conditions, and the resulting data were subtracted from the experimental data to remove the dilution effect of the drugs. Only negligible heats of dilution were observed. The same was true when injecting pure buffer into the Aβ peptide solution. A background titration, using the identical titrant solution but only the buffer solution in the sample cell, was run for each reaction, revealing no significant shift in the baseline during a typical ITC experiment. A function for the heat of dilution was generated from the background titration and subsequently subtracted from the raw ITC-derived calorimetry data to avoid adding additional noise to the background-corrected ITC data. All baseline corrections were performed using the NanoAnalyze software. Each ITC data point was collected from at least two independent measurements, and reproducible data were used. The fitting of ITC data was performed using NanoAnalyze V3.1 (TA Instruments), which also provided thermodynamic parameters. The model that best fitted the curves was the independent model. ITC provides a complete thermodynamic profile of ligand–Aβ42 interactions, including binding affinity (Kd), stoichiometry (n), enthalpy (ΔH), entropy (ΔS), and Gibbs free energy (ΔG), enabling detailed characterization of the driving forces underlying molecular recognition. The best-fit curves yield the reaction enthalpy (ΔH), the association constant (Kd), the stoichiometry (n), and the entropy (ΔS) as the thermodynamic parameters. The free energy, ΔG, was calculated by using the relationship ΔG = -RT ln Ka. The entropy (ΔS) was then calculated from ΔG = ΔH - TΔS, while the association constant (Kₐ) was determined as the reciprocal of the dissociation constant (Kd) obtained from model-fitting of the ITC binding isotherm, according to the relationship 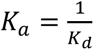

All datasets produced well-defined binding isotherms that could be reproducibly fitted using the independent-site model, providing consistent thermodynamic parameters for comparative analysis of ligand interactions with monomeric and oligomeric Aβ42.

## 3. RESULTS

High-performance liquid chromatography (HPLC) was performed as a targeted analytical control to verify the chemical stability and compatibility of representative ligands across the three distinct chemical classes studied: indoleamines (Melatonin), phytocannabinoids (THC), and peptide hormones (Insulin). Representative compounds were selected to evaluate the stability of each ligand class under the isothermal titration calorimetry (ITC) experimental conditions. Melatonin and Insulin were prioritized for mixture analysis to evaluate potential peptide–small molecule interference, while THC served as the representative for the phytocannabinoid class due to its shared physicochemical stability profile with CBD. The chromatographic profiles showed well-resolved peaks for each compound at their characteristic retention times, with no evidence of degradation or interaction-induced shifts upon mixing **(Figure S2A-C)**. These findings confirm that the ligands remained chemically stable and mutually compatible throughout the ITC experiments, indicating that the calorimetric signals originated from ligand–Aβ42 binding rather than compound instability or ligand–ligand interactions. Following analytical validation, ITC was employed to quantitatively characterize the interactions between monomeric and oligomeric Aβ42 and the four candidate ligands (melatonin, CBD, THC, and insulin) at 25 °C **(Table 1)**. Heat-of-dilution controls for each ligand were subtracted from all thermograms before data fitting to eliminate non-binding heat contributions. ITC thereby provided simultaneous determination of binding affinity (Kd), stoichiometry (n), enthalpy (ΔH), and entropy (ΔS) in a label-free solution-phase assay, enabling a comprehensive thermodynamic characterization of ligand–Aβ42 interactions.

**Table 1:** Best-fit isothermal titration calorimetry (ITC) parameters and thermodynamic values for the interactions between individual drugs and monomeric or oligomeric Aβ42.

| Reaction | Number of binding sites | Dissociation constant | Binding Constant | Molar enthalpy | Entropy contribution | Gibb’s energy (at 25℃) |  |
|  | n | Kd (M) | Ka (M<sup>-1</sup>) | ΔH (kJ/mol) | ΔS (J/molK<sup>-1</sup>) | ΔG (kJ/mol) | -TΔS (kJ/mol) |
|---|---|---|---|---|---|---|---|
| Melatonin+**M**_PWT42 | 2.4 | 1.1X10<sup>-6</sup> | 9.1E+05 | -53.13 | -64.15 | -33.9 | 19.1 |
| Melatonin+**O**_PWT42 | 1 | 7.69X10<sup>-7</sup> | **1.3E+06** | -100 | -218.3 | -34.9 | 65 |
| CBD+**M**_PWT42 | 2.12 | 1.1X10<sup>-6</sup> | 9.1E+05 | -170.8 | -458.8 | -33.9 | 136.7 |
| CBD+**O**_PWT42 | 2.6 | 5.4X10<sup>-7</sup> | **1.9E+06** | -32.3 | 11.6 | -35.8 | -3.5 |
| THC+**M**_PWT42 | 1.1 | 3.0X10<sup>-6</sup> | 3.3E+05 | -764.3 | -2458 | -31.5 | 732.5 |
| THC+**O**_PWT42 | 3.1 | 6.4X10<sup>-7</sup> | **1.5E+06** | -176.4 | -473.0 | -35.2 | 141 |
| Insulin+**M**_PWT42 | 1.1 | 4.6X10<sup>-7</sup> | 2.4E+06 | -20.57 | 52.42 | -36.1 | -15.6 |
| Insulin+**O**_PWT42 | 0.9 | 1.4X10<sup>-7</sup> | **7.1E+06** | -14.07 | 84.28 | -39.0 | -25.11 |

Isothermal titration calorimetry (ITC) revealed a specific, exothermic interaction between melatonin and monomeric Aβ42 at 25 °C. The upper panel of **Figure 2** displays the heat flow thermogram as a function of consecutive 8 µL melatonin injections, while the lower panel shows the corresponding integrated heats of reaction. Titration of melatonin (50 μM) into monomeric Aβ42 (2 μM) produced reproducible exothermic heat signals that decreased with successive injections, consistent with progressive saturation of binding sites **(Figure 2A)**. Integration of the thermogram peaks yielded a well-fitted binding isotherm with a stoichiometry (*n*) of ∼2.4, suggesting that multiple melatonin molecules engage each intrinsically disordered Aβ42 monomer. Quantitative analysis yielded a dissociation constant (Kd) of 1.1 × 10⁻⁶ M (1.1 μM) (Ka = 9.1 × 10⁵ M⁻¹), indicating moderate micromolar affinity. The interaction was enthalpy-driven (ΔH = −53.13 kJ/mol) with an unfavorable entropy contribution (ΔS = −64.15 J mol^-1^.K^-1^). This pattern is consistent with specific noncovalent interactions including hydrogen bonding, van der Waals forces, and possible π–π stacking between melatonin and aromatic residues within Aβ42. ΔS indicates a loss of conformational freedom upon complex formation. This entropy penalty is consistent with the partial ordering of the intrinsically disordered Aβ42 monomer and/or restriction of melatonin flexibility upon binding. The resulting negative Gibbs free energy (ΔG = −33.9 kJ/mol) confirms that the interaction is spontaneous under physiological conditions. The thermodynamic signature, favorable enthalpy coupled with unfavorable entropy, is characteristic of ligand binding that stabilizes specific peptide conformations and may suppress aggregation-prone states. Collectively, these data demonstrate that melatonin directly associates with monomeric Aβ42 through an enthalpy-driven mechanism, supporting its potential role in stabilizing early amyloid species and limiting aggregation.

**Figure 2:**
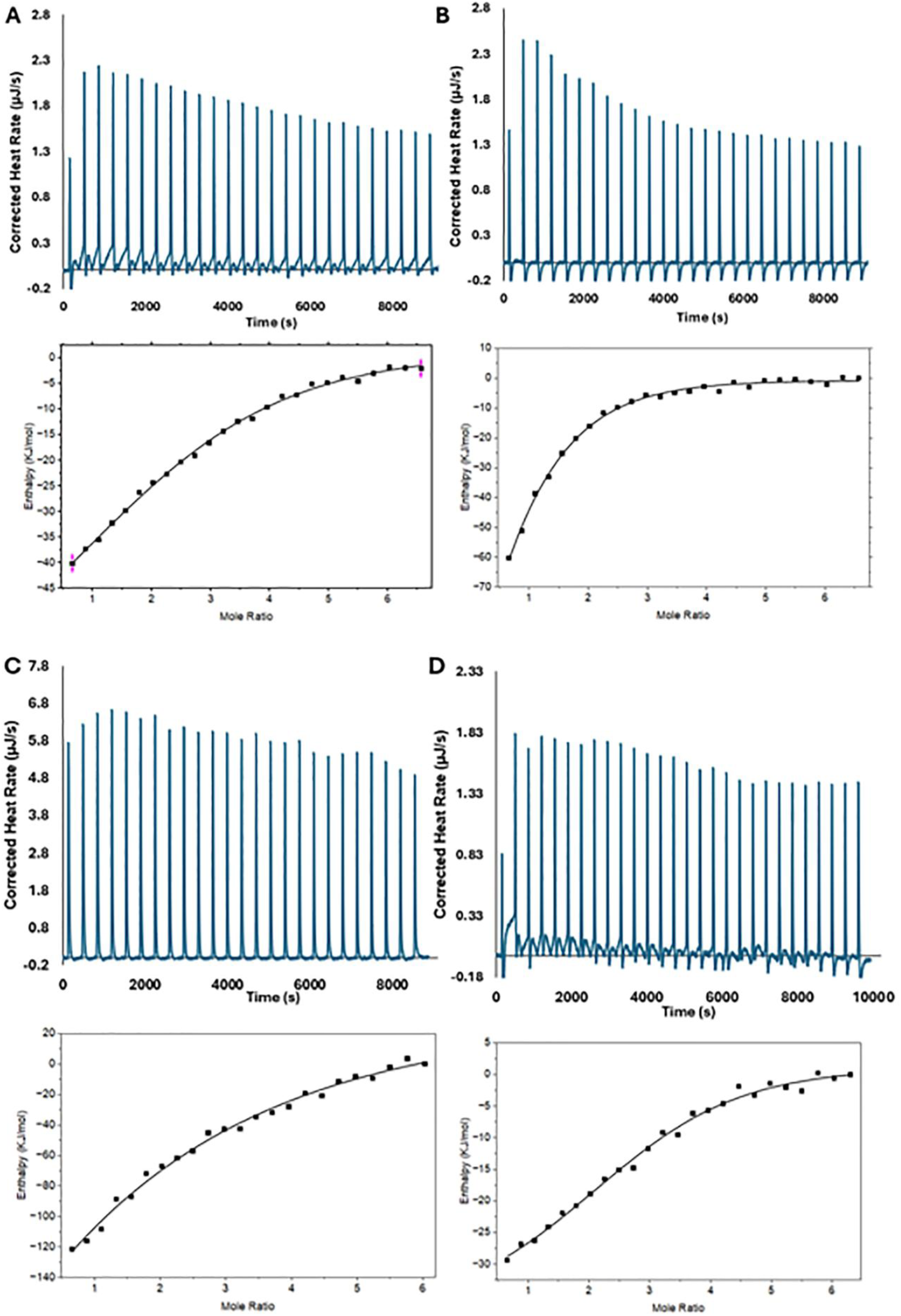
ITC titration profiles showing the interaction of **melatonin** and **CBD** with monomeric and oligomeric Aβ42. Panel subtitles correspond to the individual interactions displayed: **(A)** melatonin with monomeric Aβ42, **(B)** melatonin with oligomeric Aβ42, **(C)** CBD with monomeric Aβ42, and **(D)** CBD with oligomeric Aβ42. Aβ42 (2 μM) in 1× PBS buffer (pH 7.4) was titrated with 50 μM ligand using sequential 8 μL injections at 350 s intervals at 25 °C. The upper panels show the raw heat flow signals, and the lower panels display the integrated heat data fitted to a one-site binding model using NanoAnalyze software. The resulting thermodynamic parameters, including binding stoichiometry (*n*), dissociation constant (*K*d), enthalpy (Δ*H*), change in entropy (Δ*S*), and Gibbs energy (Δ*G),* are shown in **Table 1**. The first injection was excluded from the curve fitting.

In contrast, titrating melatonin (50 μM) into oligomeric Aβ42 (2 μM) produced pronounced and reproducible exothermic heat releases across successive titrations **(Figure 2B)**. The corresponding binding isotherm was well described by a single-site model, with a stoichiometry (*n*) of approximately 1, indicative of a one-to-one interaction between melatonin and the Aβ42 oligomeric binding unit. Quantitative analysis revealed a dissociation constant (Kd) of 7.69 × 10⁻⁷ M (0.77 μM), with an association constant (Ka) of 1.3 × 10⁶ M⁻¹, reflecting a stronger interaction than observed for the monomeric form. The binding process was characterized by an exceptionally favorable enthalpy change (ΔH = −100 kJ mol^-1^), demonstrating that the interaction is strongly enthalpy-driven. Such a large negative enthalpy suggests extensive specific noncovalent interactions, including hydrogen bonding, electrostatic contacts, and aromatic interactions between melatonin and structured regions exposed in the oligomeric Aβ42 assembly. In contrast, the binding was accompanied by a substantial unfavorable entropy change (ΔS = −218.3 J mol^-1^ K^-1^), reflecting a significant loss of conformational freedom upon complex formation. This entropy penalty is consistent with the restriction of both ligand mobility and oligomeric peptide dynamics, suggesting stabilization or rigidification of the oligomer structure upon melatonin binding. The overall Gibbs free energy change remained strongly negative (ΔG = −34.9 kJ mol^-1^), confirming spontaneity. Direct comparison of melatonin binding to monomeric and oligomeric Aβ42 highlights the resolving power of ITC in distinguishing the energetics of aggregation-state-dependent interactions. Melatonin exhibits approximately a 1.4–fold higher affinity for oligomeric Aβ42 than for the monomeric form, driven entirely by a two-fold amplification in enthalpic stabilization (ΔH shifting from −53.13 to −100 kJ mol^-1^). This thermodynamic difference between aggregation states illustrates ITC’s sensitivity in detecting structural changes associated with Aβ42 aggregation.

CBD binding to monomeric and oligomeric Aβ42 was next evaluated using the same ITC framework. Titration of CBD (50 μM) into monomeric Aβ42 (2 μM) produced a consistent exothermic heat signal with a binding isotherm well fitted by a single-site model (**Figure 2C**). The apparent stoichiometry (n) of approximately 2.1 indicates that multiple CBD molecules engage a single Aβ42 monomer, consistent with the intrinsically disordered and multivalent binding nature of the peptide. Quantitative analysis yielded a dissociation constant (Kd) of 1.1 × 10⁻⁶ M (Ka = 9.1 × 10⁵ M⁻¹), indicating a moderate micromolar affinity. The interaction was strongly enthalpy-driven (ΔH = −170.8 kJ mol^-1^) and accompanied by an unfavorable entropy change (ΔS = −458.8 J mol^-1^.K^-1^), consistent with reduced conformational flexibility of the intrinsically disordered Aβ42 peptide and constrained CBD dynamics upon complex formation. Despite the unfavorable entropy contribution, the overall Gibbs free energy change was strongly negative (ΔG = −33.9 kJ mol^-1^), confirming that CBD binding to monomeric Aβ42 is spontaneous, characteristic of ligand-induced stabilization of specific peptide conformations. In contrast, titration of CBD (50 μM) into oligomeric Aβ42 (2 μM) yielded a binding isotherm with a higher apparent stoichiometry of n ≈ 2.6, indicating multivalent CBD binding to the heterogeneous oligomer surfaces (**Figure 2D**). Binding to oligomeric Aβ42 showed increased affinity, with Kd = 5.4 × 10⁻^7^ M (Ka = 1.9 × 10⁶ M⁻¹), demonstrating stronger binding relative to the monomeric form. Notably, ITC successfully captured a marked thermodynamic divergence from the monomer, revealing a moderately favorable enthalpy change (ΔH = −32.3 kJ mol^-1^) combined with a near-neutral entropy contribution (ΔS = 11.6 J mol^-1^.K^-1^). This more balanced enthalpy–entropy profile suggests that CBD binding to oligomeric assemblies involves less overall conformational restriction and preferentially stabilizes oligomeric assemblies. The resulting Gibbs free energy change (ΔG = −35.8 kJ mol^-1^) confirms that the interaction is spontaneous and thermodynamically favorable for Oligomeric Aβ42. These results highlight ITC’s ability to distinguish aggregation–dependent binding mechanisms through both affinity and thermodynamic signatures. The enhanced affinity and enthalpy–entropy balance observed for oligomeric Aβ42 underscore the unique sensitivity of calorimetric analysis in resolving aggregation–dependent interaction mechanisms beyond traditional affinity-based assays.

Incremental titration of THC (50 μM) into monomeric Aβ42 (2 μM) produced reproducible exothermic signals, yielding an apparent stoichiometry of n ≈ 1.1 and indicating a near-1:1 binding mode (**Figure 3A**). The quantitative fitting results yielded a dissociation constant (Kd) of 3.0 × 10⁻⁶ M and an association constant (Ka) of 3.3 × 10⁵ M⁻¹, indicating small-molecule binding to an intrinsically disordered peptide. Thermodynamically, the interaction was dominated by an exceptionally favorable enthalpy change (ΔH = −764.3 kJ mol^-1^), accompanied by a very large unfavorable entropy contribution (ΔS = −2458 J mol^-1^ K^-1^). This pronounced enthalpy–entropy compensation reflects substantial conformational ordering of the intrinsically disordered Aβ42 monomer and restricted mobility of THC upon complex formation. Despite the large entropic penalty, the Gibbs free energy change remained favorable (ΔG = −31.5 kJ mol^-1^), confirming that the binding is thermodynamically spontaneous.

**Figure 3:**
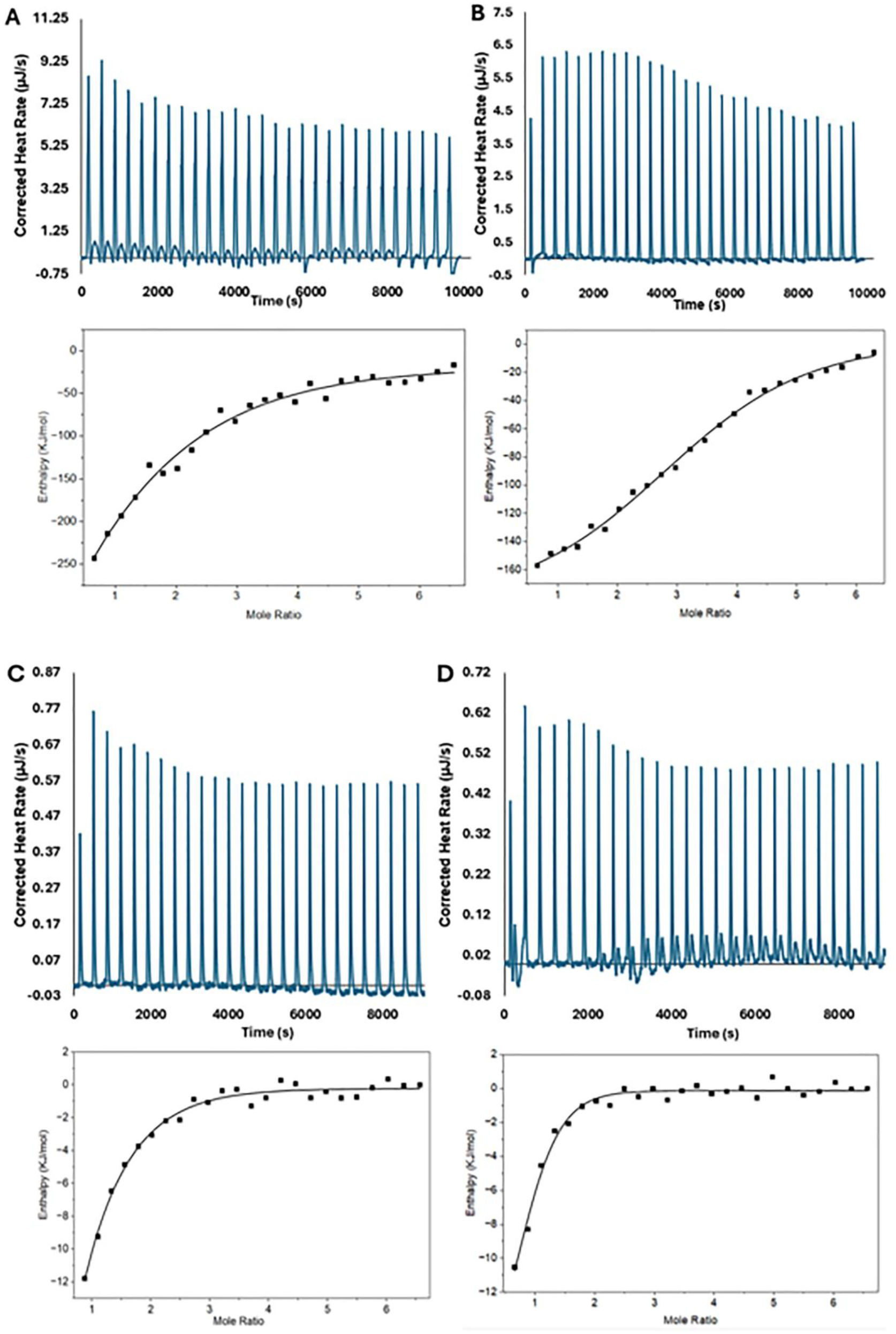
ITC titration profiles showing the interaction of **THC** and **Insulin** with monomeric and oligomeric Aβ42. Panel subtitles correspond to the individual interactions displayed: **(A)** THC with monomeric Aβ42, **(B)** THC with oligomeric Aβ42, **(C)** Insulin with monomeric Aβ42, and **(D)** Insulin with oligomeric Aβ42. Aβ42 (2 μM) in 1× PBS buffer (pH 7.4) was titrated with 50 μM ligand using sequential 8 μL injections at 350 s intervals at 25 °C. The upper panels show the raw heat flow signals, and the lower panels display the integrated heat data fitted to a one-site binding model using NanoAnalyze software. The resulting thermodynamic parameters, including binding stoichiometry (*n*), dissociation constant (*K*d), enthalpy (Δ*H*), change in entropy (Δ*S*), and Gibbs energy (Δ*G),* are shown in **Table 1**. The first injection was excluded from the curve fitting.

Titration with oligomeric Aβ42 revealed a preferential interaction with an increased binding constant Ka = 1.5 × 10 ^6^ M^-1^ (Kd = 6.4 × 10⁻^7^ M) (**Figure 3B**). The interaction is strongly enthalpy-driven, as reflected by the large negative enthalpy change (ΔH = −176.4 kJ mol^-1^), indicating that THC engages oligomeric Aβ42 through extensive favorable noncovalent interactions. Given the highly hydrophobic nature of THC, these interactions are likely dominated by hydrophobic contacts and van der Waals forces with exposed nonpolar regions of the oligomers, potentially complemented by π–π interactions with aromatic residues. The substantial unfavorable entropy change (ΔS = −473.0 J mol^-1^ K^-1^) suggests significant conformational restriction upon binding, reflecting reduced flexibility of both THC and the oligomeric peptide surface upon complex forms. The overall Gibbs free energy change remains strongly negative (ΔG = −35.2 kJ mol^-1^). Direct comparison of THC binding to monomeric versus oligomeric Aβ42 highlights the sensitivity of ITC in resolving aggregation–dependent interaction energetics. ITC clearly revealed stronger binding to oligomeric Aβ42, highlighting its ability to detect structural differences that favor hydrophobic ligand interactions.

The interaction of insulin with monomeric and oligomeric Aβ42 was next examined using ITC to evaluate how a larger, structured, and polar peptide ligand engages aggregation–dependent peptide states. Insulin exhibited submicromolar affinity for monomeric Aβ42, Kd = 4.6× 10⁻^7^ M (Ka = 2.4 × 10⁶ M⁻¹) with a balanced thermodynamic profile indicative of specific electrostatic and hydrogen–bonding interactions (**Figure 3C**). Thermodynamically, the interaction exhibits a balanced profile, with a moderately favorable enthalpy change (ΔH = −20.57 kJ mol^-1^) and a favorable entropy contribution (ΔS = 52.42 J mol^-1^ K^-1^). This balanced signature suggests that insulin binding is driven by specific noncovalent interactions, such as hydrogen bonding and electrostatic contacts, while inducing partial conformational restriction of the flexible Aβ42 monomer. The relatively modest entropy penalty indicates minimal conformational ordering upon binding, in contrast with the strongly enthalpy-driven interactions typical of hydrophobic small molecules, consistent with the more structured and polar nature of insulin. The strongly negative Gibbs free energy change (ΔG = −36.1 kJ mol^-1^) confirms spontaneous complex formation.

ITC measurements further revealed a stronger, spontaneous interaction between insulin and oligomeric Aβ42 at 25 °C (**Figure 3D**). Quantitative analysis yielded a high association constant (Ka = 7.1 × 10⁶ M⁻¹ and a corresponding dissociation constant (Kd = 1.4 × 10⁻⁷ M), indicating a preferential recognition of oligomeric Aβ42 species. The near-unity stoichiometry (n ≈ 0.9) is consistent with a specific and well–defined binding event. The binding process is thermodynamically favorable, as reflected by a large negative Gibbs free energy change (ΔG = −39.0 kJ mol^-1^) and driven predominantly by a favorable entropic contribution with a smaller enthalpic component (ΔH = −14.07 kJ mol^-1^), indicating stabilization of the insulin–Aβ42 oligomer complex. In contrast, the positive entropy change (ΔS = 84.28 J mol^-1^ K^-1^) is the dominant favorable driving force for this interaction (−TΔS ≈ −25.1 kJ mol⁻¹ versus ΔH = −14.07 kJ mol⁻¹), likely arising from desolvation and release of ordered water molecules upon complex formation rather than from conformational restriction. Unlike every other ligand–Aβ42 pair examined in this study, the insulin–oligomeric Aβ42 interaction is therefore entropy-driven rather than enthalpy-driven, a distinction that further illustrates the resolving power of full thermodynamic profiling by ITC. Comparison of insulin binding to monomeric and oligomeric Aβ42 reveals higher affinity and a more favorable free energy for the oligomeric interaction, highlighting the greater complementarity between insulin and oligomer-specific structural features. Together, these results illustrate the capability of ITC to resolve distinct thermodynamic mechanisms governing peptide–ligand interactions across aggregation states without modifying or labeling the native biomolecules.

### Energetics of Multicomponent Ligand Systems with Aβ42

To assess how multicomponent ligand systems modulate peptide-binding energetics, isothermal titration calorimetry was used to quantify interactions between drug mixtures and monomeric and oligomeric Aβ42. By recording the precise heat changes generated during competitive or cooperative binding, this approach enables direct evaluation of non–additive thermodynamic effects arising from ligand co–binding under identical experimental conditions. Furthermore, several mixtures yielded very large apparent enthalpy changes (in some cases exceeding several hundred kJ mol⁻¹); these composite values likely reflect coupled conformational transitions and multi-step association events rather than a simple 1:1 binding enthalpy, underscoring that ITC captures the full energetic complexity of these systems rather than a single binding constant. Titration of the melatonin–insulin mixture into monomeric Aβ42 produced reproducible, strongly exothermic heat signals and a well–defined binding isotherm **(Figure 4A).** The binding isotherm was well described by a single-site model with an apparent stoichiometry of *n* ≈ 4, indicating that multiple drug molecules engage a single monomeric Aβ42. The interaction exhibited moderate micromolar affinity (*K*d = 1.8 × 10⁻⁶ M; *K*ₐ = 5.6 × 10⁵ M⁻¹), and was dominated by a large favorable enthalpy change (ΔH = −500.4 kJ mol⁻¹), offset by a substantial unfavorable entropy contribution (ΔS = −1568 J mol⁻¹ K⁻¹). Despite this pronounced entropic penalty, the overall favorable free energy of binding remained strongly favorable (ΔG = −32.9 kJ mol^-1^). In contrast, the titration analysis between the **melatonin–insulin** mixture and oligomeric Aβ42 produced a lower apparent affinity (*Kd*) of 3.8 × 10⁻⁶ M (Ka = 2.6 × 10⁵ M⁻¹), indicating moderate micromolar affinity (**Figure 4B**). Binding was strongly enthalpy-driven, with a large negative enthalpy change (ΔH = −1076 kJ mol^-1^) accompanied by a substantial unfavorable entropy change (ΔS = −3506 J mol^-1^.K^-1^). The overall Gibbs free energy change remained favorable (ΔG = −30.9 kJ mol^-1^). Notably, this magnitude indicates that ITC captures a global energetic event extending beyond simple binding, integrating both ligand association and peptide conformational transitions induced by multivalent melatonin-insulin engagement. Combination index (CI) analysis revealed an antagonistic interaction mode (CI > 1), indicating that co–binding does not enhance affinity beyond that of the single ligands. This antagonism likely reflects partial competition or conformational interference between co-binding ligands.

**Figure 4:**
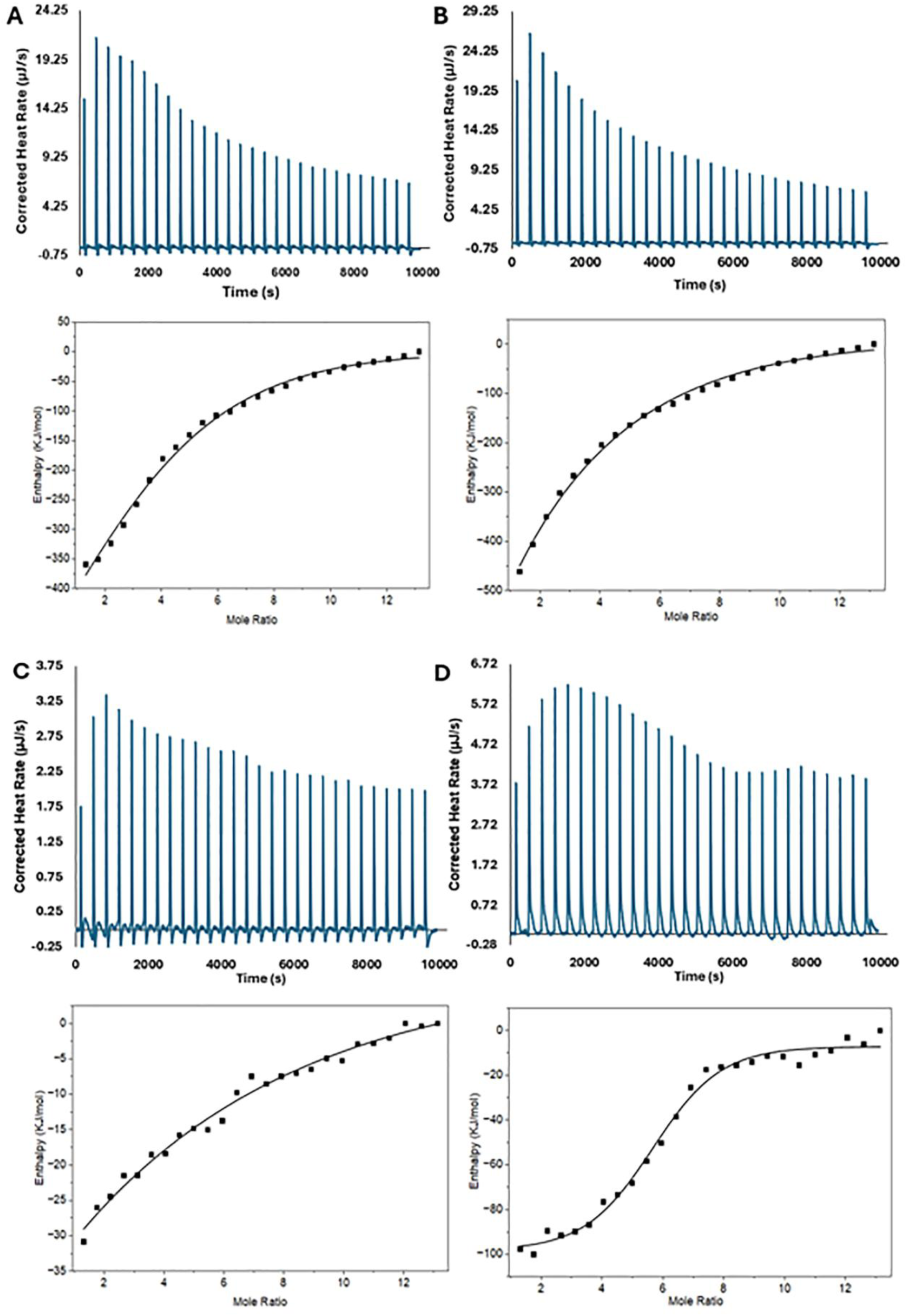
ITC titration profiles illustrating the interaction of drug mixtures with monomeric and oligomeric Aβ42. Panel subtitles correspond to the individual interaction profiles: **(A) Melatonin–Insulin** (1:1, 100 µM) with monomeric Aβ42, **(B) Melatonin–Insulin** (1:1, 100 µM) with oligomeric Aβ42, **(C) Melatonin–THC** (1:1, 100 µM) with monomeric Aβ42, and **(D) Melatonin–THC** (1:1, 100 µM) with oligomeric Aβ42. Aβ42 (2 µM) in 1× PBS buffer (pH 7.4) was titrated with ligand using sequential injections of 8 µL every 350 s at 25 °C. The upper panels show the raw heat flow data, while the lower panels display the integrated heat flow data fitted to a one-site binding model using NanoAnalyze software. The derived thermodynamic parameters, including binding stoichiometry (*n*), dissociation constant (*K*d), enthalpy (Δ*H*), change in entropy (Δ*S*), and Gibbs energy (Δ*G),* are shown in **Table 2**. The first injection was excluded from the curve fitting.

**Table 2.** Best-fit isothermal titration calorimetry parameters and thermodynamic values for the interactions of 1:1 compound mixtures with monomer and oligomer Aβ42. Ligand combinations generally exhibited comparable or reduced binding affinities relative to individual ligands, with dissociation constants predominantly in the micromolar range **(Table S3)**.

| Reaction | Number of binding Site | Dissociation constant | Binding Constant | Molar enthalpy | Entropy contribution | Gibbs energy (at 25°C) |
|  | n | Kd (M) | Ka (M<sup>-1</sup>) | ΔH (kJ/mol) | ΔS (J/molK<sup>-1</sup>) | ΔG (kJ/mol) |
|---|---|---|---|---|---|---|
| Melatonin/Insulin+**M**_PWT42 | 4 | 1.8E-06 | **5.6E+05** | -500.4 | -1568 | -32.8 |
| Melatonin/Insulin+**O**_PWT42 | 2.5 | 3.8E-06 | 2.6E+05 | -1076 | -3506 | -30.9 |
| Melatonin/THC+**M**_PWT42 | 4.6 | 2.8E-06 | 3.6E+05 | -42.41 | -36.01 | -31.7 |
| Melatonin/THC+**O**_PWT42 | 5.8 | 5.9E-07 | **1.7E+06** | -105.5 | -234.6 | -35.5 |
| Melatonin/CBD+**M**_PWT42 | 2.9 | 1.5E-06 | 6.7E+05 | -45.06 | -39.77 | -33.2 |
| Melatonin/CBD+**O**_PWT42 | 3.7 | 9.8E-07 | **1.0E+06** | -49.04 | -49.41 | -34.2 |
| THC/Insulin+**M**_PWT42 | 7.9 | 1.33E-06 | 7.5E+05 | -744.6 | -2385 | -33.5 |
| THC/Insulin+**O**_PWT42 | 8.3 | 6.6E-07 | **1.5E+06** | -417.5 | -1282 | -35.2 |
| CBD/Insulin+**M**_PWT42 | 1.6 | 2.9E-06 | 3.5E+05 | -849.2 | -2742 | 31.7 |
| CBD/Insulin+**O**_PWT42 | 3.6 | 2.5E-06 | **4.0E+05** | -599.9 | -1905 | -31.2 |

ITC analysis yielded a Kd of 2.8 × 10⁻⁶ M (Ka = 3.6 × 10⁵ M⁻¹), corresponding to a moderate micromolar affinity for the interaction of **melatonin-THC** with Aβ42 monomers (**Figure 4C**). The interaction was enthalpy-driven (ΔH = −42.41 kJ mol^-1^), reflecting combined noncovalent interactions. The relatively modest unfavorable entropy change (ΔS = −36.01 J mol^-1^.K^-1^) indicates relatively flexible binding. The overall negative free energy change (ΔG = −31.7 kJ mol^-1^) confirms spontaneous binding, resulting in an antagonistic interaction mode **(Table S3).** In contrast, ITC demonstrated a strong and reproducible exothermic interaction between the **melatonin–THC** mixture and oligomeric Aβ42 at 25 °C **(Figure 4D).** The binding isotherm was well fit by a single-site model with an apparent stoichiometry of n ≈ 5.8, indicating extensive multivalent engagement of the oligomeric assemblies. Thermodynamic analysis demonstrated a submicromolar binding affinity (Kd = 5.9 × 10⁻⁷ M; *Ka* = 1.7 × 10⁶ M^-1^), representing approximately 4.7–fold stronger binding than observed for monomeric Aβ42. The interaction was enthalpy-driven (ΔH = −105.5 kJ mol^-1^), accompanied by a pronounced unfavorable entropy change (ΔS = −234.6 J mol^-1^ K^-1^), indicating strong enthalpic contributions and increased conformational ordering. The resulting Gibbs free energy change remained strongly favorable (ΔG = −35.5 kJ mol^-1^). CI **(Table S3)** analysis reveals that the melatonin–THC combination exhibits an antagonistic interaction mode, indicating non–cooperative binding arising from partial competition or conformational interference. Although some mixtures showed increased apparent affinity toward oligomeric Aβ42, ITC revealed that these effects were driven by enthalpy–entropy compensation rather than true synergistic binding, reinforcing the necessity of full thermodynamic profiling over simple affinity measurements.

ITC analysis of **melatonin-CBD** to a monomeric Aβ42 solution at pH 7.4, 25 °C is presented in **Figure 5A**. The dissociation constant for the interaction of the drug mixture **melatonin-CBD** in a ratio of 1:1 is found to be (Kd = 1.5 × 10⁻⁶ M; Ka = 6.7 × 10⁵ M⁻¹), indicative of specific binding with moderate micromolar affinity. Notably, this affinity is comparable to that observed for the individual ligands, implying that the combined formulation does not substantially increase binding strength beyond individual ligand contributions. The binding process was strongly enthalpy-driven (ΔH = −45.06 kJ mol^-1^), accompanied by an unfavorable entropy change (ΔS = −39.77 J mol^-1^ K^-1^). The overall negative Gibbs free energy change (ΔG= −33.2 kJ mol^-1^) confirms spontaneity. On the other hand, ITC showed an exothermic interaction between the **melatonin-CBD** mixture and preformed Aβ42 oligomers with a (Kd = 9.8 × 10⁻⁷ M; Ka = 1.0 × 10⁶ M⁻¹) (**Figure 5B**). The binding remained strongly enthalpy-driven (ΔH = −49.04 kJ mol^-1^) with entropy change (ΔS = −49.41 J mol^-1^ K^-1^), suggesting similar thermodynamic behavior, consistent with constrained binding (ΔG = −34.2 kJ mol^-1^). CI analysis indicates an antagonistic interaction mode for the melatonin–CBD combination despite enhanced affinity toward oligomeric Aβ42. Importantly, ITC reveals that this antagonism moderates binding to monomeric Aβ42 while preserving measurable interaction with oligomeric species, demonstrating how calorimetric analysis can resolve controlled, non–additive binding behavior that is not evident from affinity measurements alone.

**Figure 5:**
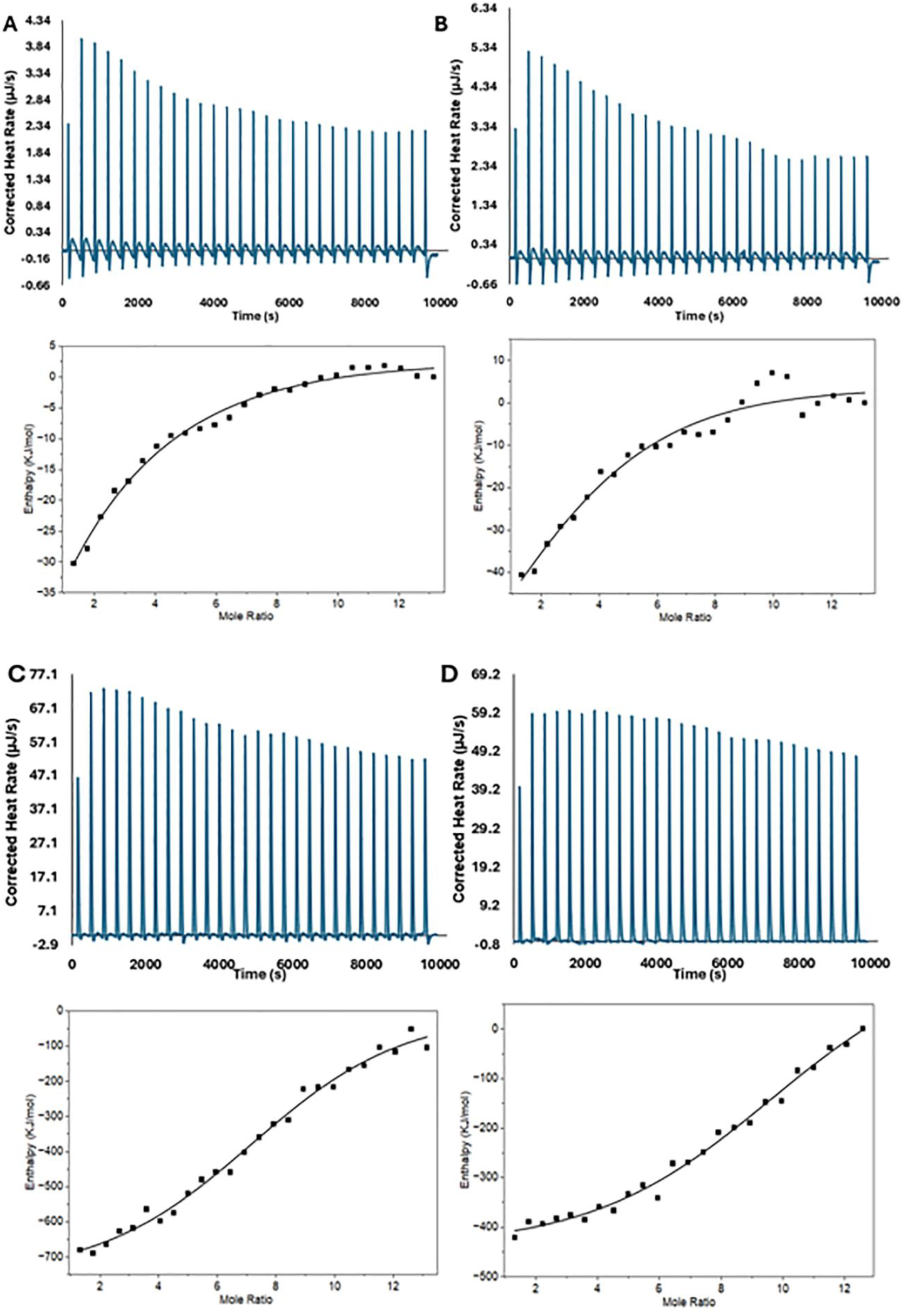
ITC titration profiles illustrating the interaction of drug mixtures with monomeric and oligomeric Aβ42. Panel subtitles correspond to the individual interaction profiles: **(A) Melatonin–CBD** (1:1, 100 µM) with monomeric Aβ42, **(B) Melatonin–CBD** (1:1, 100 µM) with oligomeric Aβ42, **(C) THC-insulin** (1:1, 100 µM) with monomeric Aβ42, and **(D) THC-insulin** (1:1, 100 µM) with oligomeric Aβ42. Aβ42 (2 µM) in 1× PBS buffer (pH 7.4) was titrated with the ligand using sequential 8 µL injections every 350 s at 25 °C. The upper panels show the raw heat flow data, while the lower panels display the integrated heats fitted to a one-site binding model using NanoAnalyze software. The derived thermodynamic parameters, including binding stoichiometry (*n*), dissociation constant (*K*d), enthalpy (Δ*H*), change in entropy (Δ*S*), and Gibbs energy (Δ*G),* are shown in **Table 2**. The first injection was excluded from the curve fitting.

Titration of the **THC–insulin** mixture into monomeric Aβ42 produced pronounced negative heat deflections (**Figure 5C)**, indicating an exothermic binding event. The well-fitted model yielded a dissociation constant (Kd) of 1.33 × 10⁻⁶ M (Ka = 7.5 × 10⁵ M⁻¹). The interaction was dominated by an exceptionally favorable enthalpy change (ΔH = −744.6 kJ mol^-1^), reflecting favorable noncovalent contacts, likely by insulin, together with hydrophobic and van der Waals contributions mediated by THC. This binding was accompanied by a large unfavorable entropy change (ΔS = −2385 J mol^-1^ K^-1^), consistent with severe conformational restriction. Despite the pronounced entropy penalty, the Gibbs free energy change remained strongly negative (ΔG = −33.5 kJ mol^-1^). In contrast, the interaction between **THC–insulin** and oligomeric Aβ42 yielded a Kd of 0.66 μM (Kd = 6.6 × 10⁻⁷ M; Ka = 1.5 × 10⁶ M⁻¹) (**Figure 5D**). The interaction exhibited a favorable enthalpy change (ΔH = −417.5 kJ mol^-1^) and a large unfavorable entropy change (ΔS = −1282 J mol^-1^ K^-1^), indicating enhanced enthalpic stabilization and increased conformational constraint. The overall Gibbs free energy change was strongly negative (ΔG = −35.2 kJ/mol). CI analysis indicates that the THC–insulin mixture exhibits an antagonistic binding mode reflecting competition between THC and Insulin for overlapping binding regions. Critically, ITC quantitatively resolves this non–additive behavior, confirming that increased affinity does not indicate cooperative binding. The preferential targeting of oligomeric Aβ42 through a controlled, antagonistic mechanism highlights the power of calorimetric analysis to dissect multiligand interactions and aggregation–state–dependent thermodynamic outcomes that are not predictable from individual ligand behavior alone.

**Figure 6A** represents the isothermal titration calorimetric profiles for the interaction between monomeric Aβ42 and **CBD-Insulin mixture,** with an apparent stoichiometry of *n* ≈ 1.6. This indicates limited multivalent engagement and suggests that the ligand mixture interacts with only a limited number of accessible binding sites on the intrinsically disordered Aβ42 monomer. The dissociation constant (Kd) obtained from the binding isotherm was of magnitude in the µM range, 2.9 µM (Kd = 2.9 × 10⁻⁶ M; Ka = 3.45 × 10⁵ M⁻¹). Thermodynamically, the interaction was dominated by a large favorable enthalpy change (ΔH = −849.2 kJ mol^-1^) counterbalanced by a substantial conformational restriction upon complex formation (ΔS = −2742 J mol^-1^ K^-1^). The overall Gibbs free energy change remained favorable (ΔG = −31.7 kJ mol^-1^). The pronounced enthalpy–entropy compensation suggests an induced-fit binding mechanism that stabilizes transient monomeric conformations. The combination index (CI > 1; **Table S3**) further indicates that the CBD–insulin mixture exhibits an antagonistic interaction mode.

**Figure 6:**
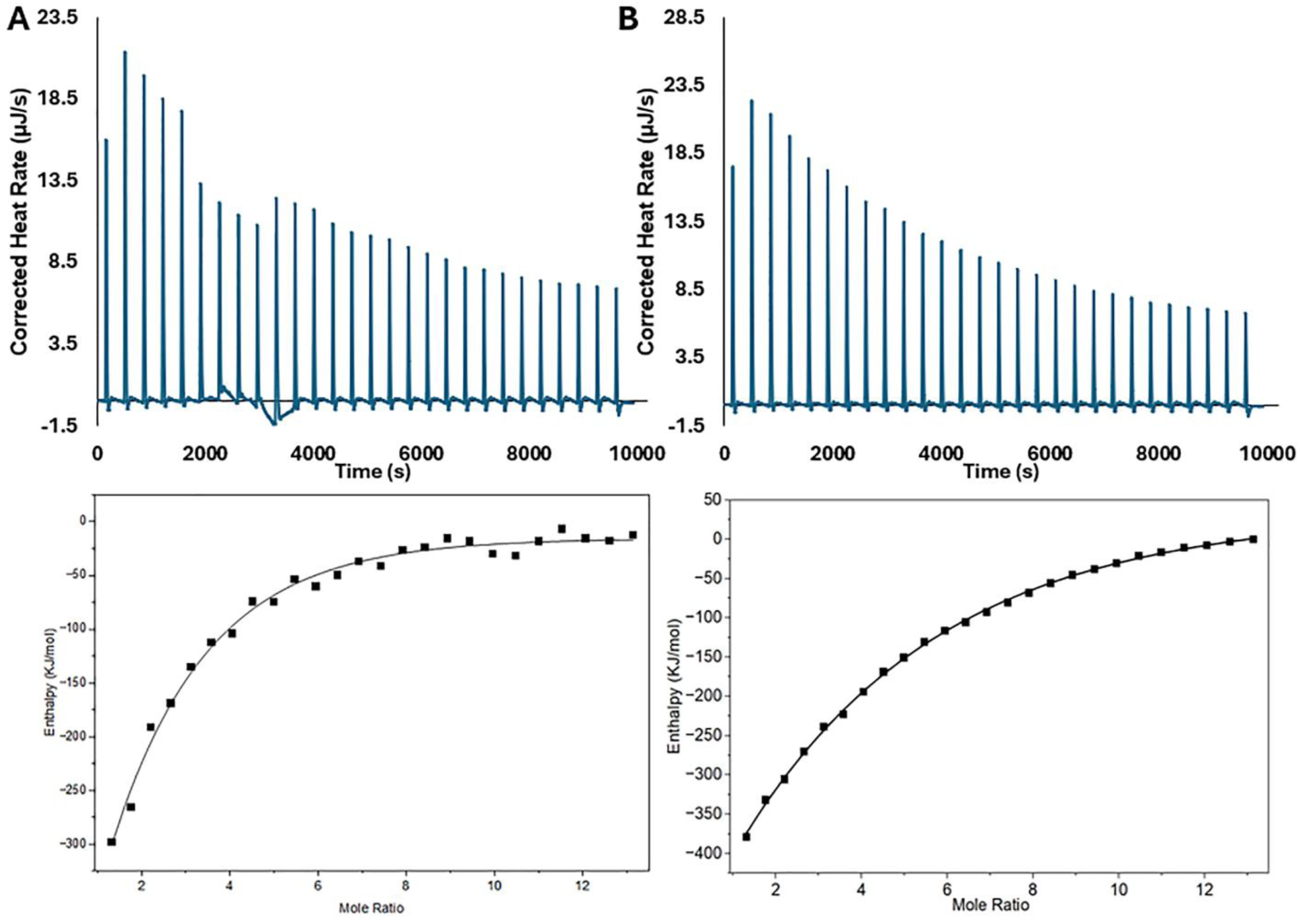
ITC titration profiles illustrating the interaction of drug mixtures with monomeric and oligomeric Aβ42. Panel subtitles correspond to the individual interaction profiles: **(A) CBD-insulin** (1:1, 100 µM) with monomeric Aβ42, **(B) CBD-insulin** (1:1, 100 µM) with oligomeric Aβ42. Aβ42 (2 µM) in 1× PBS buffer (pH 7.4) was titrated with the ligand using sequential 8 µL injections every 350 s at 25 °C. The upper panels show the raw heat-flow data, while the lower panels display the integrated heat-flow data fitted to a one-site binding model using NanoAnalyze software. The derived thermodynamic parameters, including binding stoichiometry (*n*), dissociation constant (*K*d), enthalpy (Δ*H*), change in entropy (Δ*S*), and Gibbs energy (Δ*G),* are shown in **Table 2**. The first injection was excluded from the curve fitting.

The calorimetric study of the interaction between the **CBD–insulin** mixture and oligomeric Aβ42 showed a dissociation constant value of Kd = 2.5 µM (2.5 × 10⁻⁶ M (Ka = 4.0 × 10⁵ M⁻¹) with a binding stoichiometry of *n* ≈ 3.6, indicating multivalent engagement of heterogeneous oligomeric surfaces (**Figure 6B)**. The interaction was exothermic, with a large favorable enthalpy change (ΔH = −599.9 kJ mol^-1^), counterbalanced by a significant entropy change (ΔS = −1905 J mol^-1^ K^-1^), reflecting increased structural ordering of the oligomeric assembly upon ligand association. The overall negative Gibbs free energy (ΔG = −31.2 kJ mol^-1^) confirms that the interaction is thermodynamically spontaneous. Despite enhanced multivalent engagement with oligomeric Aβ42, thermodynamic profiles (CI > 1) indicate that the CBD–insulin combination maintains an antagonistic interaction, reflecting non–cooperative binding behavior. The increased affinity observed for oligomeric Aβ42 is therefore attributable to greater surface heterogeneity and binding capacity rather than synergistic ligand interactions. Importantly, ITC reveals that this antagonism enables controlled modulation of oligomer binding without excessive stabilization of the aggregate structure. Collectively, these findings highlight the ability of ITC to distinguish binding affinity from interaction mode, providing detailed thermodynamic insight into how ligand binding evolves with the aggregation state of Aβ42.

## 4. DISCUSSION

The central objective of this study was to establish isothermal titration calorimetry (ITC) as a rigorously quantitative label-free analytical platform for dissecting ligand interactions with structurally heterogeneous peptide assemblies (38). Unlike fluorescence, surface plasmon resonance, or pull-down assays, ITC simultaneously determines binding affinity, stoichiometry, enthalpy, and entropy in a single solution-phase experiment, providing the complete thermodynamic signature of molecular recognition without labels or immobilization (39). Melatonin, CBD, THC, and insulin were each evaluated individually and as pairwise mixtures with Aβ42 because AD is a multifactorial disease for which single-target therapies have shown limited success, and resolving whether these ligands engage Aβ42 additively, synergistically, or antagonistically is directly relevant to combination-therapy design. Aβ42 was employed as a representative aggregation–prone model system to directly test the capability of ITC to resolve aggregation–state–dependent interaction mechanisms. Its monomeric and oligomeric forms differ substantially in conformational dynamics, surface accessibility, and multivalent binding potential, making Aβ42 a stringent system for evaluating how ligand binding behavior changes with assembly state. ITC-based comparison across aggregation states resolved differences in affinity, stoichiometry, and thermodynamics, and systematic analysis of melatonin, CBD, THC, insulin, and their equimolar combinations revealed how chemically diverse ligands engage structurally dynamic biomolecular targets. Because Aβ42 monomers and oligomers exhibit highly divergent structural and toxicological profiles, defining how ligands engage each form is essential for determining whether a candidate selectively targets the aggregation state most relevant to disease.

Single–ligand titrations defined intrinsic thermodynamic profiles, including the dissociation constant (Kd), binding stoichiometry (n), enthalpy change (ΔH), entropy change (ΔS), and Gibbs free energy (ΔG) (40), thereby defining the intrinsic interaction landscape of each ligand across distinct Aβ42 aggregation states. These parameters allowed mechanistic interpretation of binding, distinguishing interactions driven by specific intermolecular contacts from those associated with conformational restrictions and solvent reorganization. By establishing this baseline, ITC provides an indispensable quantitative framework against which multiligand and mixture effects can be quantitatively interpreted, a resolution unavailable through affinity-only or indirect binding assays.

A major strength of ITC lies in its ability to extend beyond single–ligand analysis to rigorously interrogate multicomponent binding systems. Equimolar (1:1) ligand–mixture titrations, combined with CI analysis, enabled direct classification of ligand–ligand interactions as additive, synergistic, or antagonistic that cannot be inferred from affinity measurements alone. CI values greater than one for all tested combinations (CI > 1) melatonin/insulin, melatonin/THC, melatonin/CBD, THC/insulin, and CBD/insulin **(Table S3)** indicate antagonistic interactions, suggesting partial competition or conformational interference that reduces the second ligand’s binding efficiency. Importantly, antagonistic binding in this thermodynamic sense does not necessarily imply reduced efficacy. These thermodynamic signatures are consistent with heterogeneous engagement of Aβ42 by the mixtures, potentially involving partial masking of hydrophobic or electrostatic surfaces and modulation of oligomeric assemblies without rigidly stabilizing them into pathogenic conformations; confirming these structural interpretations would require complementary structural methods. Critically, this classification of antagonism versus synergy is accessible only through the full thermodynamic decomposition that ITC uniquely provides; no affinity-only assay can make this distinction.

Across ligands tested, oligomeric Aβ42 displayed consistently stronger binding affinities than the monomeric form **(Table 1; Table S1)**, consistent with increased surface heterogeneity and multivalent binding capacity. Among the individual ligands, insulin exhibited the strongest binding affinity for oligomeric Aβ42 (Kd = 0.14 µM), likely mediated by a combination of π–π stacking, hydrophobic contacts, and salt-bridge interactions (41), while melatonin, CBD, and THC exhibited preferential binding to Aβ42 oligomers, though to a lesser extent than insulin. Among the combinations, the **melatonin–THC** mixture displayed the strongest interaction with oligomeric Aβ42 (Kd = 0.59 µM). Mixture experiments revealed an increase in stoichiometry (n) relative to individual ligand titrations, suggesting simultaneous engagement of multiple accessible regions of Aβ42. However, higher stoichiometry did not necessarily correspond to stronger affinity, supporting the view that the interactions are multivalent but not cooperative. This distinction between multivalency and cooperativity is accessible only through ITC’s simultaneous measurement of n and ΔH; affinity-only techniques cannot resolve it. For combinations containing insulin (e.g., ΔH = −417.5 to −1076 kJ mol^-1^), the large enthalpic magnitudes likely reflect coupled conformational transitions and warrant verification by complementary structural methods. In amyloid systems, excessive stabilization of aggregates may preserve pathogenic conformations, underscoring that non-cooperative multivalent engagement, rather than uncontrolled affinity enhancement, may represent the more therapeutically favorable binding mode. Individual ligands define intrinsic binding capability; mixtures show moderated binding due to ligand–ligand competition.

To mechanistically interpret the observed thermodynamic behaviors, it is essential to consider the distinct chemical and structural properties of each ligand and how they influence interaction energetics. Melatonin possesses well-established antioxidant, anti-inflammatory, and neuroprotective properties, all highly relevant to AD (42). Melatonin inhibits Aβ aggregation by disrupting imidazole–carboxylate (His–Asp) salt bridges that stabilize fibrillar assemblies (43), consistent with the favorable enthalpic ITC signature observed here. It shifts β-sheet-rich structures toward less ordered conformations, destabilizing preformed aggregates (44–46). CBD, a non-psychoactive phyto-cannabinoid, modulates multiple molecular targets, including serotonin, vanilloid, and adenosine receptors, as well as glutamatergic signaling pathways (47, 48), mitigating Aβ42 neurotoxicity primarily through hydrophobic interactions with peptide residues (49, 50). Similarly, THC, the principal psychoactive cannabis component, acts via cannabinoid receptors (CB1/CB2) (51). THC, as a hydrophobic ligand, interacts directly with Aβ oligomers via nonpolar contacts within the C–terminal region, disrupting stabilizing intermolecular interactions and destabilizing protofibrillar structures (52, 53), consistent with its stronger ITC-measured affinity for oligomeric versus monomeric Aβ42. Insulin, a highly polar peptide, binds via hydrogen bonding and electrostatic interactions (54–56), as reflected in its markedly stronger enthalpic ITC contribution. These mechanistic differences underscore the irreplaceable value of ITC: only a technique that simultaneously resolves enthalpic and entropic driving forces can distinguish polar, hydrogen-bond and electrostatically-driven binding (melatonin, insulin) from hydrophobic-contact-driven binding (CBD, THC) within the same experimental platform.

Because a single ligand is unlikely to engage all relevant binding surfaces, multiligand systems probe how complementary interaction modes integrate thermodynamically, a question uniquely addressable by ITC. Within this context, coexisting, interfering, and competing interactions produce distinct aggregation-state-dependent thermodynamic signatures that ITC resolves directly. By comparing individual and mixture titrations under identical conditions, ITC precisely quantifies how ligand combinations alter binding affinity, stoichiometry, and enthalpy–entropy balance. **Melatonin-insulin** mixtures reveal ligand–ligand interference; the equimolar design used here cannot determine which ligand drives this effect, which would require sequential or component-subtracted titrations. Such interference may arise from competition for overlapping sites, steric hindrance, or conformational changes induced by one ligand that limit accessibility for the second (57). The melatonin–THC combination shows enhanced affinity for oligomeric Aβ42 while retaining antagonistic interaction modes: THC’s hydrophobic interactions and melatonin’s π–π and hydrogen-bonding contributions may act concurrently, producing a thermodynamic profile reflecting both complementarity and competition.

In the **melatonin-CBD** mixture, melatonin’s amphiphilic character engages polar and aromatic Aβ42 regions (58), while hydrophobic CBD targets nonpolar regions that stabilize β-sheet-rich oligomers (49). In the **THC-Insulin** mixture, THC inserts into exposed nonpolar regions, disrupting hydrophobic cores and oligomer–oligomer interactions (53), while insulin engages polar and charged residues electrostatically (59). Together, they provide simultaneous hydrophobic and polar engagement. ITC resolves that increased surface coverage does not lead to cooperative binding; instead, thermodynamic profiles indicate constrained conformational flexibility consistent with restricted oligomer growth. In the CBD–insulin binding, complementary hydrophobic and polar engagement increases surface coverage without cooperativity, suggesting controlled stabilization rather than excessive conformational locking. These results illustrate the utility of ITC for multiligand analysis: it simultaneously resolves how mechanistically distinct ligands engage complementary physicochemical regions of dynamic targets, quantifying thermodynamic consequences without labels, immobilization, or indirect readouts.

A defining strength of ITC is its direct calorimetric quantification of both enthalpic and entropic contributions in the same experiment. Several drug combinations, particularly those containing insulin, drive substantially more negative ΔH and ΔS values than their individual ligands, a thermodynamic signature entirely inaccessible to affinity-based assays. The enhanced enthalpic contribution (60), directly quantified by ITC heat measurements, reflects additional stabilizing contacts, including hydrogen bonding and van der Waals interactions. Where an entropic penalty is observed, it likely reflects reduced conformational flexibility and increased solvent structuring upon complex formation; where entropy is instead favorable, as for insulin and oligomeric CBD binding, this points to desolvation-driven contributions instead. In either case, ITC resolves the thermodynamic cost of binding, not just its affinity. Collectively, these thermodynamic signatures demonstrate that effective modulation of aggregation-prone systems cannot be inferred solely from affinity metrics. The balance between enthalpic stabilization and entropic flexibility, quantitatively resolved by ITC, determines whether ligand interactions are cooperative, competitive, or controlled. By integrating individual- and mixture-based titrations, ITC provides a comprehensive mechanistic framework for evaluating how multiligand systems engage heterogeneous biomolecular targets. Future integration of structural approaches such as NMR, cryo-EM, or molecular simulations together with cellular and in vivo studies will be essential to link these thermodynamic patterns to specific structural changes and biological outcomes.

## 5. CONCLUSION

Thermodynamic analysis of biomacromolecule–ligand interactions is essential for understanding the molecular mechanisms that govern protein structure–function relationships. In this study, ITC was employed to systematically investigate the binding interactions of melatonin, CBD, THC, insulin, and their equimolar combinations with monomeric and oligomeric Aβ42. All individual ligands demonstrated preferential binding to oligomeric Aβ42, indicating selective recognition of the aggregation-prone form. By combining individual and mixture titrations, this study distinguishes intrinsic ligand properties from combination-specific effects, revealing that interaction behavior depends not only on binding affinity but also on interaction mode. The Ligand combinations exhibited CI values greater than one, consistent with an antagonistic binding mode, suggesting multivalent engagement without necessarily enhancing overall binding strength. The pronounced enthalpic contributions observed for several ligand–Aβ42 interactions underscore the sensitivity of ITC for capturing complex interaction energetics; however, they may also reflect coupled conformational transitions or aggregation-related effects, and therefore warrant validation through complementary structural and functional approaches. Collectively, these findings establish ITC as a powerful platform for resolving aggregation-state–dependent and multicomponent biomolecular interactions in Aβ42 systems, providing a thermodynamically informed foundation for the rational design of future multivalent therapeutic strategies.

## AUTHOR CONTRIBUTIONS

D.R. prepared HFIP-treated Aβ42 monomers and oligomer samples, performed the ITC experiments and HPLC, conducted data analysis and interpretation, generated the visualizations, and wrote the manuscript. M.G., K.J., and I.M. prepared stock drug solutions and performed ITC control experiments and carried out ITC instrument maintenance, including complete system cleaning and water–water wash titrations. Q.Z. contributed to conceptualization and critically reviewed and revised the manuscript. M.G., K.J., and J.M. reviewed the manuscript draft. C.C. conceived and supervised the project and provided conceptual guidance. All authors reviewed, edited, and approved the final manuscript.

## Declaration of Generative AI and AI-Assisted Technologies

During the preparation of this manuscript, the authors used generative AI-assisted tools to check grammar, improve sentence structure, and enhance the clarity and readability of the text. All scientific content, interpretations, and information were independently reviewed and verified by all authors. The authors take full responsibility for the accuracy, integrity, and final content of the published work.

