## Supplemental Files for "Isothermal Titration Calorimetry as a Multiligand Platform for Resolving Non-Additive Melatonin, Cannabinoid, and Insulin Binding to Aβ42"

*Correspondence: ccao@usf.edu; Tel.: +1-813-396-0742


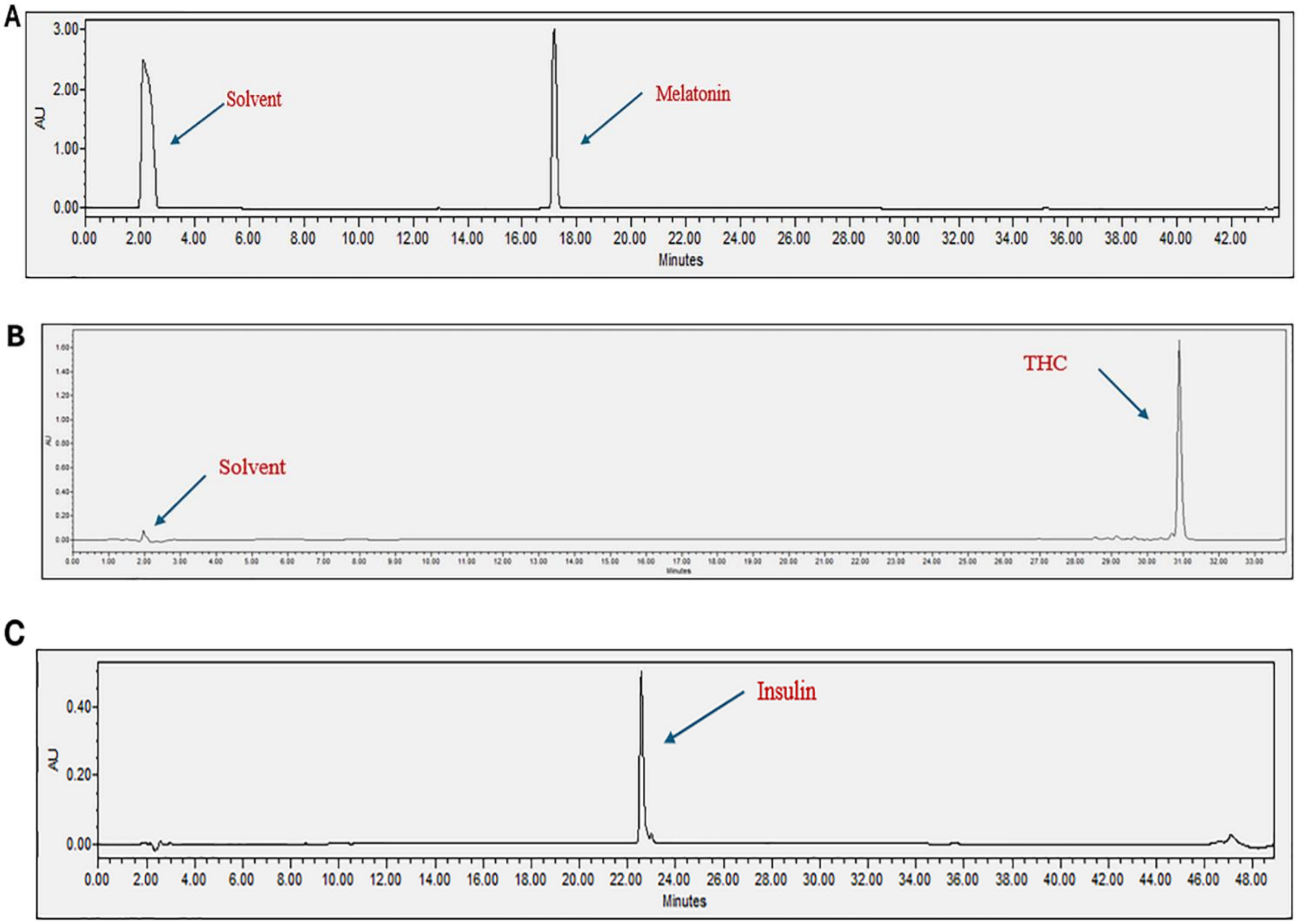

**Figure S1.** Reverse-phase HPLC separation profiles of **melatonin**, **THC**, and **insulin**. Representative chromatograms showed the separation of melatonin **(A)**, THC **(B)**, and insulin **(C)** with retention times (Rt) of 17.1, 31.0, and 23.0 min, respectively. Analyses were performed using reverse-phase HPLC on a C18 column with a binary solvent system consisting of 0.1% aqueous TFA and acetonitrile. A linear acetonitrile gradient (0–100% over 50 min) was applied at a flow rate of 0.3 mL $min^{-1}$ at 25 °C, with UV detection at 215 nm.

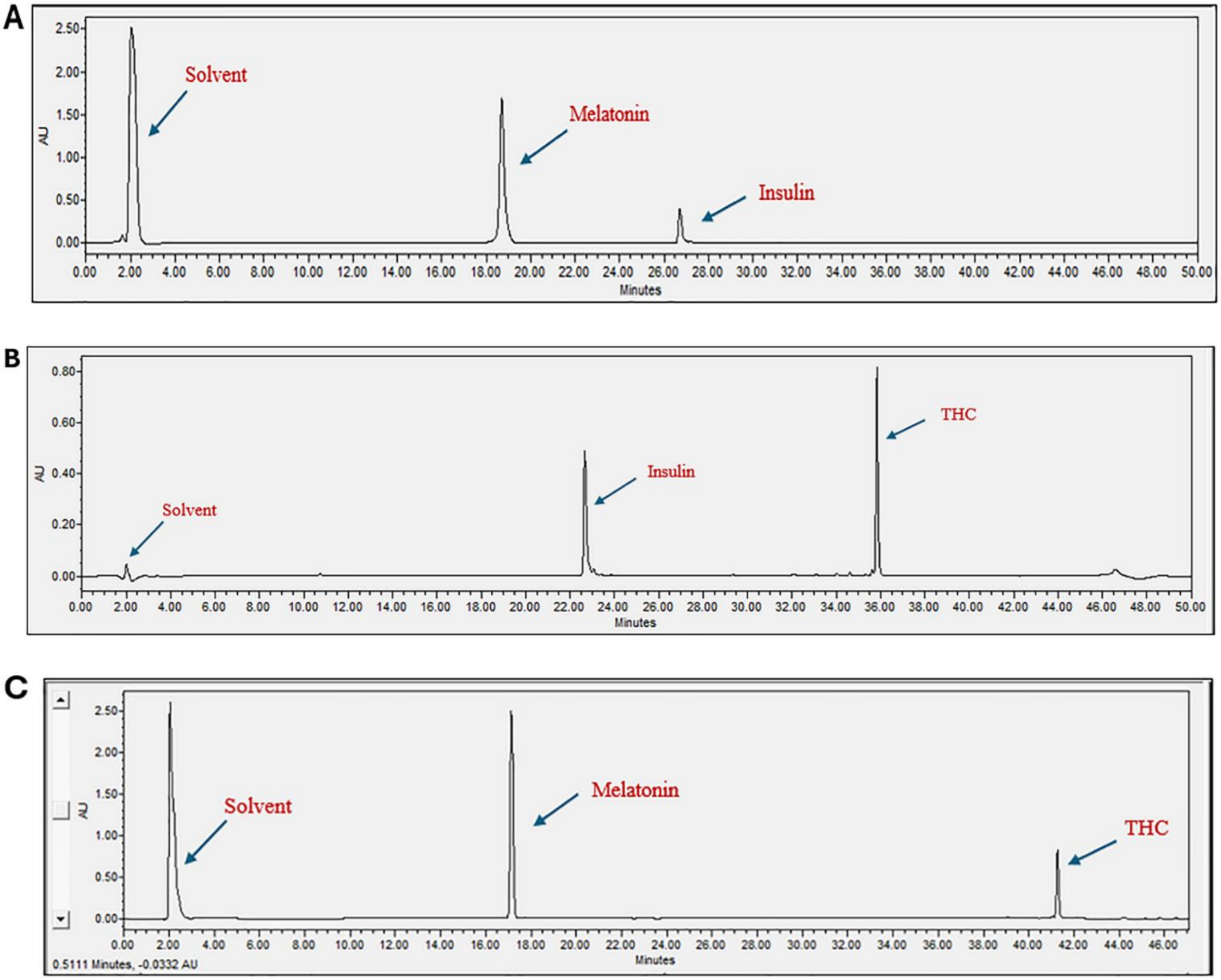



**Figure S2.** Reverse-phase HPLC profiles of drug mixtures. Representative chromatograms of equimolar drug mixtures showed **Melatonin/Insulin** (**A**; Rt = 18.7 and 26.7 min), **THC/Insulin** (**B**; Rt = 22.7 and 35.8 min), and **Melatonin/THC** (**C**; Rt = 17.1 and 41.3 min). Separation was performed by reversed-phase HPLC on a C18 column using a binary solvent system of 0.1% aqueous TFA and acetonitrile. A linear acetonitrile gradient (0–100% over 50 min) was applied at a flow rate of 0.3 mL $min^{-1}$ at 25 °C, with UV detection at 215 nm.

**Table S1.** Thermodynamic parameters obtained from isothermal titration calorimetry (ITC) for the interactions of individual ligands, melatonin, cannabidiol (CBD), $\Delta^9$-tetrahydrocannabinol (THC), and insulin, with monomeric and oligomeric Aβ42. The table presents the enthalpy change ($\Delta H$), Gibbs free energy change ($\Delta G$), and entropic contribution ($-T\Delta S$) derived from model fitting.

| Reaction | $\Delta H$ (kJ/mol) | $\Delta G$ (kJ/mol) | $-T\Delta S$ (kJ/mol) |
| --- | --- | --- | --- |
| Melatonin+M_Aβ42 | -53.13 | -33.9 | 19.1 |
| Melatonin+O_Aβ42 | -100 | -34.9 | 65 |
| CBD+M_Aβ42 | -170.8 | -33.9 | 136.7 |
| CBD+O_Aβ42 | -32.3 | -35.8 | -3.5 |
| THC+M_Aβ42 | -764.3 | -31.5 | 732.5 |
| THC+O_Aβ42 | -176.4 | -35.2 | 141 |
| Insulin+M_Aβ42 | -20.57 | -36.1 | -15.6 |
| Insulin+O_Aβ42 | -14.07 | -39 | -25.11 |

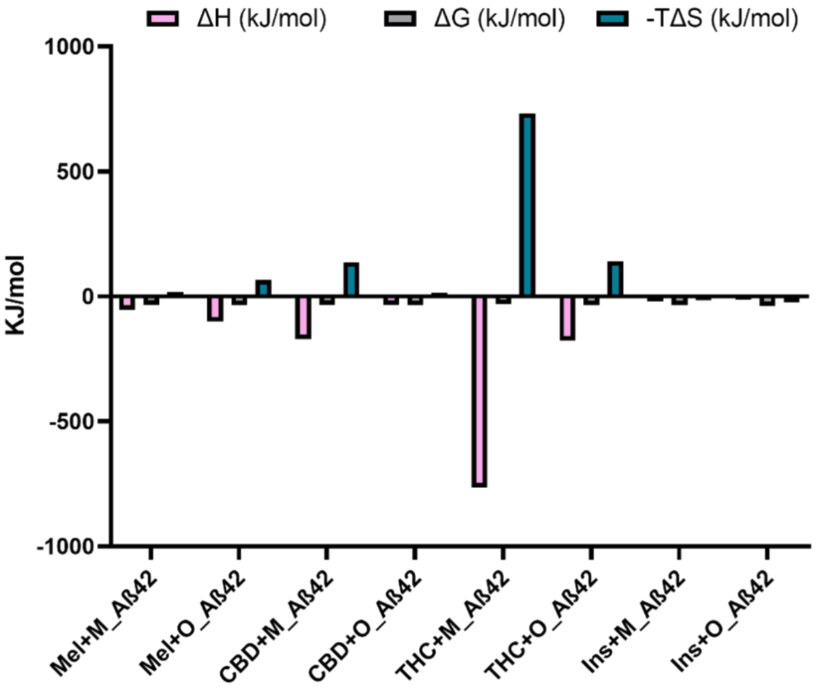


**Figure S3. Thermodynamic contributions to ligand binding to Aβ42**. Comparison of the enthalpic ($\Delta H$), Gibbs free energy ($\Delta G$), and entropic ($-T\Delta S$) contributions to the interactions of individual ligands with monomeric (M) and oligomeric (O) Aβ42, as determined by isothermal titration calorimetry (ITC). The thermodynamic profiles illustrate the relative contributions of enthalpy and entropy to the overall binding free energy for each ligand combination.

**Table S2.** Thermodynamic parameters derived from isothermal titration calorimetry (ITC) for the interactions of drug combinations, melatonin/insulin, melatonin/THC, melatonin/CBD, THC/insulin, and CBD/insulin, with monomeric and oligomeric Aβ42. The table summarizes the enthalpy change ($\Delta H$), Gibbs free energy change ($\Delta G$), and entropic contribution ($-T\Delta S$) obtained from model fitting.

| Reactions | $\Delta H$ (kJ/mol) | $\Delta G$ (kJ/mol) | $-T\Delta S$ (kJ/mol |
| --- | --- | --- | --- |
| M/Ins+M_Aβ42 | -500.4 | -32.8 | 467.3 |
| M/Ins+O_Aβ42 | -1076 | -30.9 | 1045 |
| M/THC+M_Aβ42 | -42.41 | -31.7 | 10.7 |
| M/THC+O_Aβ42 | -105.5 | -35.5 | 70 |
| M/CBD+M_Aβ42 | -45.06 | -33.2 | 11.9 |
| M/CBD+O_Aβ42 | -49.04 | -34.2 | 14.7 |
| THC/Ins+M_Aβ42 | -744.6 | -33.5 | 711 |
| THC/Ins+O_Aβ42 | -417.5 | -35.2 | 382 |
| CBD/Ins+M_Aβ42 | -849.2 | -31.7 | 817 |
| CBD/Ins+O_Aβ42 | -599.9 | -31.2 | 567.7 |

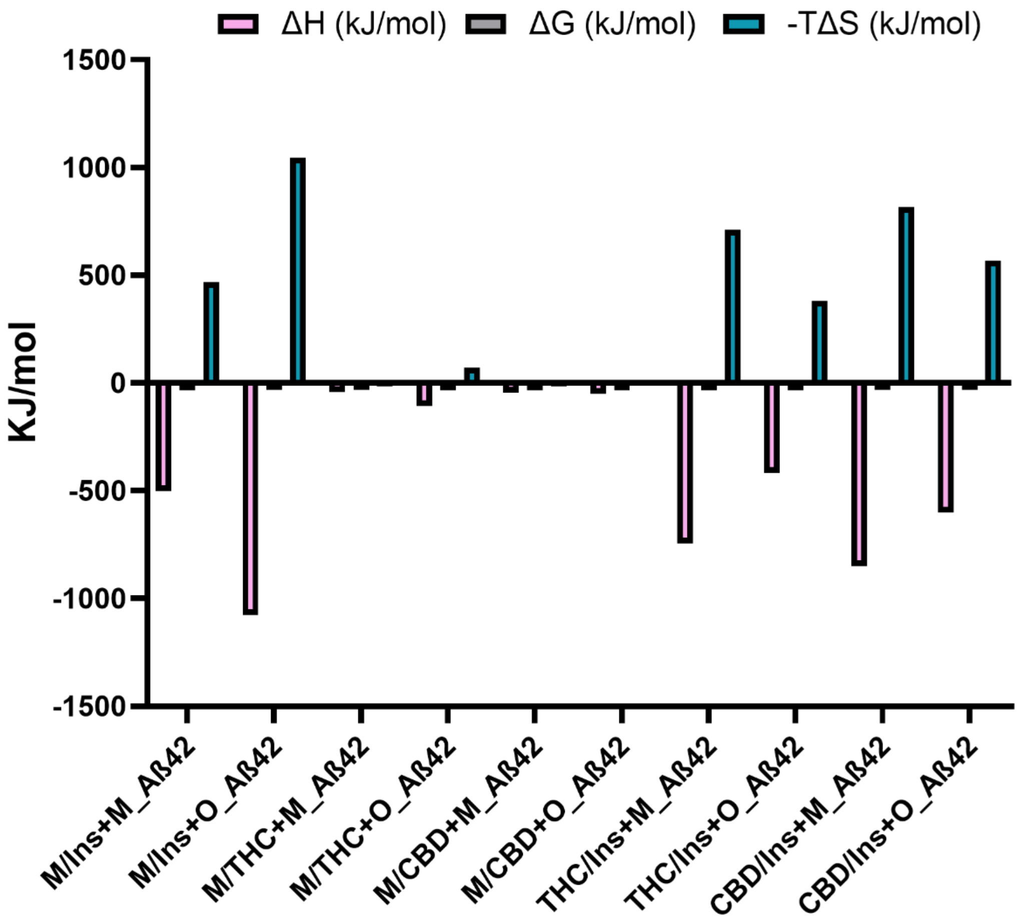

**Figure S4.** Thermodynamic parameters derived from isothermal titration calorimetry (ITC) for the five pairwise ligand combinations, melatonin/insulin, melatonin/THC, melatonin/CBD, THC/insulin, and CBD/insulin interacting with monomeric (M_Aβ42) and oligomeric (O_Aβ42) Aβ42. Enthalpy (ΔH, pink), Gibbs free energy (ΔG, gray), and entropy contribution (−TΔS, green) are shown for each ligand-Aβ42 combination. Insulin-containing combinations exhibited substantially larger enthalpic and entropic contributions than melatonin–cannabinoid pairs despite comparable Gibbs free energy values, indicating that ligand identity strongly shapes the energetic driving forces of Aβ42 binding independent of overall binding affinity.

**Table S3.** Combination index (CI) values calculated from dissociation constants (Kd) obtained by isothermal titration calorimetry (ITC) for individual drugs and their corresponding mixtures (melatonin/insulin, melatonin/THC, melatonin/CBD, THC/insulin, and CBD/insulin) interacting with monomeric and oligomeric Aβ42. CI values were derived by comparing the experimentally measured Kd for each drug combination with the expected Kd for the individual ligand interactions. Combination index (CI) values were calculated using the equation (CI = ({Kd, combo}/{Kd,drug1}) + ({Kd, combo}/{Kd,drug2})), where ({Kd, combo}) represents the experimentally determined dissociation constant of the drug mixture and ({Kd,drug1}) and ({Kd,drug2}) represent the dissociation constants of the individual drugs. CI < 1, CI = 1, and CI > 1 indicate synergistic, additive, and antagonistic interactions, respectively.

| | | Kd (M) | | | | |
|---|---|---|---|---|---|---|
| **SN** | **Reactions** | **Combo** | **Drug 1** | **Drug 2** | **CI** | **Kd (μM)** |
| 1 | Mel (50 μM) + Insulin (50 μM) with PWT42 Monomers 2 μM | 1.80E-06 | 1.10E-06 | 4.60E-07 | 5.549407115 | 1.8 |
| 2 | Mel (50 μM) + Insulin (50 μM) with PWT42 Oligomers 2 μM | 3.80E-06 | 7.69E-07 | 1.40E-07 | 32.08433959 | 3.8 |
| 3 | Mel (50 μM) + THC (50 μM) with PWT42 Monomers 2 μM | 2.80E-06 | 1.10E-06 | 3.00E-06 | 3.478787879 | 2.8 |
| 4 | Mel (50 μM) + THC (50 μM) with PWT42 Oligomers 2 μM | 5.90E-07 | 7.69E-07 | 6.50E-07 | 1.674922477 | 0.59 |
| 5 | Mel (50 μM) + CBD (50 μM) with PWT42 Monomers 2 μM | 1.50E-06 | 1.10E-06 | 1.10E-06 | 2.727272727 | 1.5 |
| 6 | Mel (50 μM) + CBD (50 μM) with PWT42 Oligomers 2 μM | 9.80E-07 | 7.69E-07 | 5.40E-07 | 3.08919713 | 0.98 |
| 7 | THC (50 μM) + Insulin (50 μM) with PWT42 Monomers 2 μM | 1.33E-06 | 3.00E-06 | 4.60E-07 | 3.334637681 | 1.33 |
| 8 | THC (50 μM) + Insulin (50 μM) with PWT42 Oligomers 2 μM | 6.60E-07 | 6.50E-07 | 1.40E-07 | 5.72967033 | 0.66 |
| 9 | CBD (50 μM) + Insulin (50 μM) with PWT42 Monomers 2 μM | 2.90E-06 | 1.10E-06 | 4.60E-07 | 8.940711462 | 2.9 |
| 10 | CBD (50 μM) + Insulin (50 μM) with PWT42 Oligomers 2 μM | 2.50E-06 | 5.40E-07 | 1.40E-07 | 22.48677 | 2.5 |

### Oligomer Characterization

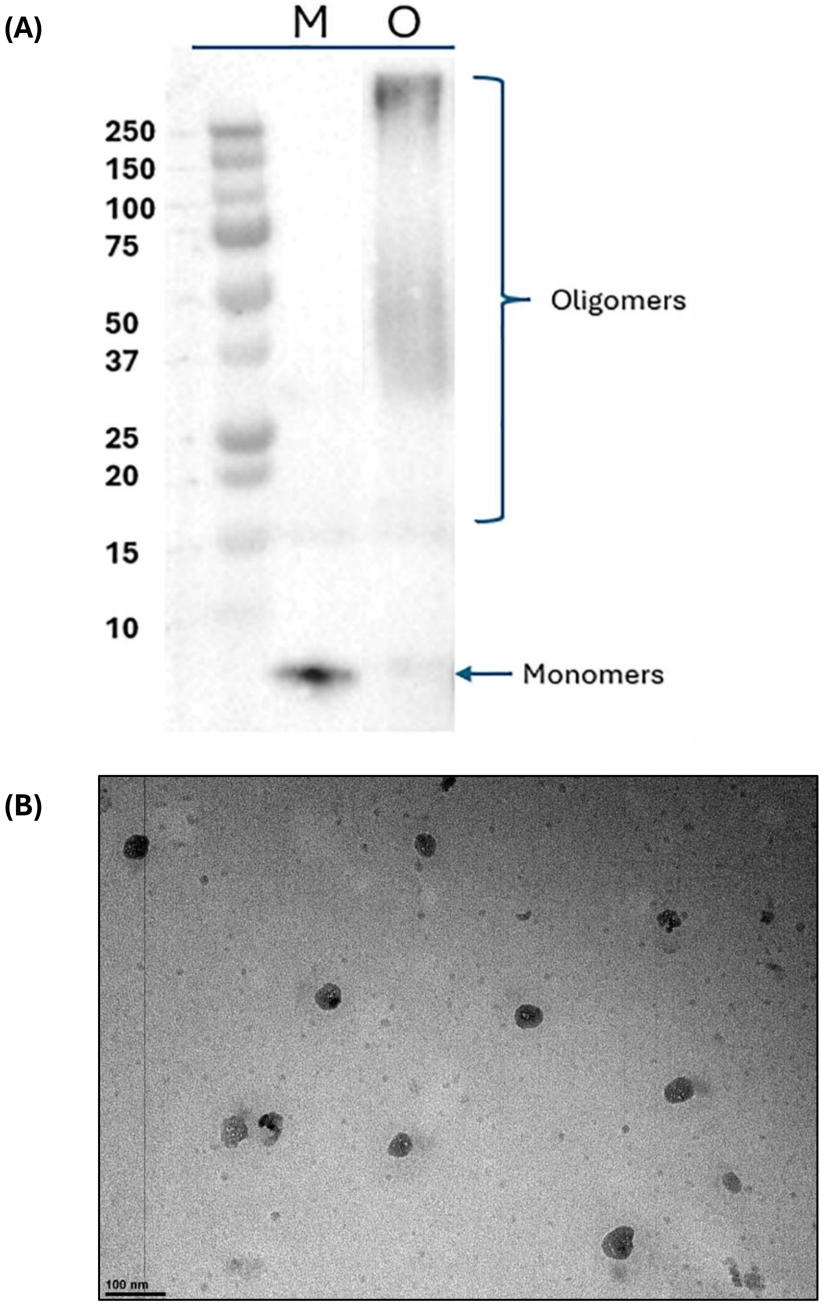


**Figure S5.** Characterization of Aβ42 oligomeric assemblies by a Western blot analysis and transmission electron microscopy (TEM). **(A)** Western blot analysis of monomeric **(M)** and oligomeric **(O)** Aβ42. The monomeric sample shows a predominant low-molecular-weight band (~4–5 kDa), whereas the oligomeric preparation exhibits a broad distribution of higher-molecular-weight species, indicative of heterogeneous oligomer formation. The diffuse banding pattern in the oligomer lane reflects the presence of multiple oligomeric states with varying sizes. **(B)** Representative TEM image of oligomeric Aβ42 showing dispersed, non-fibrillar spherical aggregates consistent with oligomeric assemblies. Scale bar: 100 nm. Together, these data confirm the successful preparation of monomeric and oligomeric Aβ42 species and support the use of these samples for subsequent thermodynamic characterization by ITC.
